# Visualizing Functional State Landscapes of Intracellular Biomolecule Assemblies by Genetically Encoded Vibrational Proteins

**DOI:** 10.64898/2026.12.11.773324

**Authors:** Hongjian He, Yuwei Sun, Zefan Li, Guangrui Ding, Jing Zhang, George Abu Aqel, Dashan Dong, Mingsheng Li, Meng Zhang, Haonan Lin, Xinyan Teng, Shuo Yuan, Lulu Jiang, Hui-wang Ai, Ji-Xin Cheng

## Abstract

Transitions between functional states of biomolecular assemblies underpin cell growth and dysfunction, yet remain difficult to resolve in cells. Here, we report nitrile-containing genetically encoded vibrational proteins (GEVPs) in which the nitrile vibrational signatures, spatially resolved by hyperspectral stimulated Raman scattering imaging, distinguish assembly functional states through the vibrational Stark effect. A linear discriminant analysis model trained on vibrational signatures of assemblies with defined states further decodes functional state landscapes in samples under new treatment conditions. By GEVPs, we spatially revealed the distribution of distinct functional states, as well as stimulus-induced state transitions across chromatin, tau aggregates, and FUS condensates within cells. We further uncovered dose-dependent induction of intracellular tau fibrillization by arachidonic acid and revealed that mCherry fusion alters intermolecular packing within FUS condensates compared with untagged FUS. Together, GEVPs establish a broadly applicable framework for mapping functional states across diverse biomolecular complexes, providing new insights into cellular development and dysfunction.

## INTRODUCTION

Cellular functions arise from dynamic changes in the functional states of biomolecular assemblies.^1,2^ A central question in cell biology is how these changes regulate cellular processes and contribute to disease progression. Biomolecules reorganize into assemblies such as chromatin, transcriptional condensates, stress granules, and pathological protein aggregates in response to physiological and pathological stimuli, regulating diverse biochemical processes involved in gene expression, signal transduction, stress adaptation, and disease progression.^3^ Thus, spatially resolving the functional states of biomolecular assemblies is essential for understanding how assembly states contribute to cellular adaptation or dysfunction. However, even with identical molecular components, changes in molecular organization can lead to distinct functional states by reshaping intermolecular interactions, molecular packing, and local physicochemical states.^4,5^ Therefore, understanding cellular function requires not only identifying molecular composition and localization, but also determining the functional states of biomolecular assemblies, and tracking how their proportions and spatial distributions change in response to stimuli. However, direct visualization and quantitative mapping of such heterogeneous functional-state landscapes and their dynamic transitions in living systems remain a grand challenge.

Current imaging technologies provide valuable insights into molecular localization and abundance, whereas their inherent limitations constrain the study of functional-state dynamics in living systems. Cryo-electron microscopy and cryo-electron tomography resolve molecular architectures at near-atomic resolution, providing unparalleled structural detail.^6^ However, these approaches barely can directly capture functional-state transitions in living cells.^7^ Moreover, the low throughput further limits the characterization of heterogeneous, transient, or stimulus-responsive states across large cellular populations.^7,8^ Fluorescence microscopy enables live cell biomolecular imaging with high spatiotemporal resolution. Advanced modalities have further expanded its information capacity. For example, time-resolved fluorescent proteins developed by Tan et al. encode fluorescence lifetime as an additional optical dimension, enabling multiplexed live cell imaging.^9^ Nevertheless, bulky fluorescent labels, such as fluorescent proteins, can perturb protein folding, intermolecular interactions, and assembly properties, potentially altering the native molecular organization of assemblies formed by the host protein.^10,11^ Moreover, fluorescence imaging primarily provides information on molecular localization and abundance, while the molecular organization underlying the assembly functional states often remains indirectly inferred.^12^ Immunoimaging can distinguish functional states through state-specific antibodies or molecular markers, but such measurements remain marker-dependent rather than providing a direct readout of the assembly state. Moreover, quantitative comparison across states is challenging because different state-specific antibodies can differ in affinity, epitope accessibility, labeling efficiency, and steric accessibility. ^13,14^ Thus, the immunofluorescence intensities do not directly reflect the relative abundance of the corresponding states. Together, the existing imaging technologies excel at revealing the location and abundance of molecules, but remain poorly suited for directly visualizing how a biomolecular assembly emerges, evolves, and transitions in living cells. These limitations underscore the need to develop next-generation molecular reporters and imaging approaches that can preserve spatial information and further decipher the functional states of biomolecular assemblies.

As biomolecular assemblies transition between functional states, changes in molecular organization, intermolecular interactions, hydration, electrostatics, and structural heterogeneity reshape the local physicochemical properties experienced by constituent molecules. We therefore reasoned that a small vibrational reporter embedded within an assembly-forming biomolecule could translate these organization-dependent changes into measurable spectroscopic features. Conceptually, we propose that assembly functional states can be inferred from spectroscopic signatures through a mathematical relationship. Intracellular biomolecular assemblies with experimentally defined functional states could provide characteristic spectral signatures for establishing this relationship. A machine learning model could then learn the correspondence between spectroscopic features and assembly functional states. Once established, the same model could be applied pixel by pixel to hyperspectral images acquired under new treatment conditions, decoding functional-state distribution and estimating the relative representation of each state within individual assemblies. Here, relative representation refers to the relative extent to which pixels within an individual assembly are associated with each reference functional state. Thus, this encoding-decoding framework transforms spectroscopic features into a way of identifying and mapping functional states of biomolecular assemblies in cells.

An attractive functional reporter is the nitrile (C≡N) group. Comprising only two atoms, C≡N is approximately three orders of magnitude smaller than a fluorescent protein in volume, and thus minimally perturbs the native properties of the host protein. Moreover, C≡N stretching vibration lies within the spectrally cell-silent window, enabling selective detection in complex intracellular environments.^15^ More importantly, building on the vibrational Stark effect pioneered by Boxer and coworkers^16–18^, both the vibrational frequency and spectral linewidth of C≡N are sensitive to local electrostatic, dipole-dipole, and hydrogen-bonding interactions^17–20^, which are shaped by molecular organization in different assembly functional states. Briefly speaking, the C≡N vibrational frequency reflects the average local electric field projected along C≡N, with additional contributions from hydrogen bonding^18^, whereas the spectral linewidth reflects the heterogeneity and dynamics of local molecular interactions^20,21^. Therefore, a genetically encoded nitrile group within a biomolecular assembly can serve as an intrinsic molecular reporter, translating the local physicochemical states that are shaped by molecular packing and intermolecular interactions within the assembly into C≡N vibrational signatures. Despite solid in vitro characterizations^22^, such vibrational responses remain largely unexplored for functional-state visualization inside cells.

Since proteins are the major components of biomolecular assemblies, we used assembly-forming proteins to probe the functional states of biomolecular assemblies. Through site-specific incorporation of nitrile-containing unnatural amino acids using genetic code expansion^23,24^, the nitrile group can be positioned at specific sites within the assembly-forming proteins. As assemblies undergo functional-state transitions, the changes in molecular packing and intermolecular interactions alter the vibrational features of C≡N groups, generating C≡N spectral signatures associated with distinct functional states. By learning the correspondence between assembly functional states and C≡N vibrational features, functional-state information can be encoded into these signatures and subsequently decoded to identify assembly states. These engineered proteins, termed genetically encoded vibrational proteins (GEVPs), can be expressed directly in living cells, enabling spatial mapping of assembly functional states and stimulus-induced changes in a cellular context.

To spatially resolve nitrile vibrational signatures inside cells, we implement stimulated Raman scattering (SRS)^25^ for imaging GEVPs in the cell-silent window. Unlike spontaneous Raman spectroscopy, which is limited by weak scattering efficiency and slow spectral acquisition, SRS provides chemically selective imaging within cells with high sensitivity, rapid acquisition speed, and diffraction limited spatial resolution.^26^ Previous studies have established SRS imaging of bioorthogonal vibrational tags, including alkynes and isotope labels, for visualizing biomolecular distributions and metabolic processes^27^. More recently, nitrile-based probes have enabled SRS imaging of intracellular zinc ions through electronic pre-resonance enhancement^28^, and genetically encoded Raman tags have been developed for protein localization^29^. These studies demonstrate the capability of SRS microscopy to visualize biomolecules and monitor biochemical changes in living cells. Despite these advances, imaging the functional states of intracellular biomolecule assemblies via the vibrational Stark effect has not been reported. Here, we deploy hyperspectral SRS (hSRS) imaging to preserve both spatial and spectral information, enabling pixel-wise analysis of nitrile spectra within all intracellular molecular assemblies. Because the nitrile reporters are detected within the cell-silent window, hSRS achieves highly selective imaging with minimal interference from endogenous biomolecules. To facilitate the detection of C≡N, which has a smaller Raman scattering cross-section than C≡C, we employed unnatural amino acids with C≡N conjugated to an aromatic ring to enhance sensitivity^30^. Furthermore, we combined a tightly focused optical configuration and self-supervised denoising^31^ to enhance C≡N detection within biomolecule assemblies.

To systematically decode functional states from C≡N vibrational features, we resorted to machine learning.^32^ The framework begins by establishing experimentally defined functional states of intracellular biomolecular assemblies and acquiring the corresponding C≡N vibrational signatures as references for model training. Once trained, the model was applied to new samples by projecting pixel-wise vibrational features into the learned discriminant space. The LDA model assigns each pixel a probability of association with each experimentally defined functional state based on its C≡N vibrational features. These probabilities enable spatial mapping and estimation of the relative representation of different functional states within individual biomolecular assemblies. Importantly, rather than relying solely on discrete state assignments, the framework retained continuous variations in classification probabilities, providing insight into spectroscopically intermediate regions and potential transitional states.

Using this framework, we visualized stimulus-induced chromatin remodeling, distinct pathological states of tau assemblies and transitions between these states, and transitions of FUS protein between two functionally distinct condensates. Such information is beyond the reach of cryo-electron microscopy and fluorescence microscopy. Importantly, because different functional states within each system are read out from the same C≡N reporter, GEVPs can estimate the relative representation of different functional states within the same biomolecular assembly, a capability that is difficult to achieve using conventional immuno-based methods because state-specific antibodies cannot be directly compared quantitatively^14^. We further uncovered a previously unrecognized dose-dependent induction of intracellular tau fibrillization by arachidonic acid. Intriguingly, we find that commonly used fluorescent protein tags such as mCherry perturb FUS packing in a condensate. Together, we establish a GEVP-based encode-decode framework that converts assembly functional states into measurable vibrational signatures and then translates these signatures into the landscape of assembly functional state. Besides imaging molecular identity, abundance, or localization, our strategy enables visualization of functional states and functional transitions in living systems. The GEVPs are genetically encoded, minimally perturbative, and broadly applicable through the increasingly used vibrational microscopes^33^. Together, this work establishes a conceptual foundation for chemical bond-based functional imaging of proteins and opens a new avenue for systematically mapping the functional states of biomolecular systems in living organisms.

## RESULTS

### Design of Genetically Encoded Vibrational Proteins (GEVPs) and Spectroscopic Characterization

As illustrated in **Figure 1A**, the GEVP platform follows a sequential workflow including genetic encoding, establishment of biologically defined reference states, acquisition of state-specific vibrational signatures, machine learning model training, hyperspectral SRS imaging of samples under test conditions with unknown state distribution, and spatial decoding of assembly functional states. More specifically, nitrile-bearing noncanonical amino acids are genetically incorporated into assembly-forming proteins^23^ to generate GEVPs, in which the C≡N group serves as a small vibrational reporter. Because the functional states of biomolecular assemblies are closely linked to molecular organization, changes in molecular packing and intermolecular interactions alter the local physicochemical state around C≡N reporter, thereby encoding assembly functional states into distinct nitrile vibrational signatures through vibrational Stark effect. These signatures are acquired by hSRS microscopy, with spectral quality improved through self-supervised denoising^31^. C≡N spectra acquired from biologically defined reference states were used to train a machine learning model termed linear discriminant analysis (LDA).^34^ The trained model was subsequently applied to the hSRS data obtained from samples under test conditions with unknown state distribution after denoising to decode the functional state landscapes of biomolecule assemblies within cells. Through this workflow, GEVPs establish a bidirectional link between assembly functional states and the corresponding vibrational signatures, enabling subcellular mapping of heterogeneous functional states of intracellular biomolecular assemblies.

**Figure 1.**
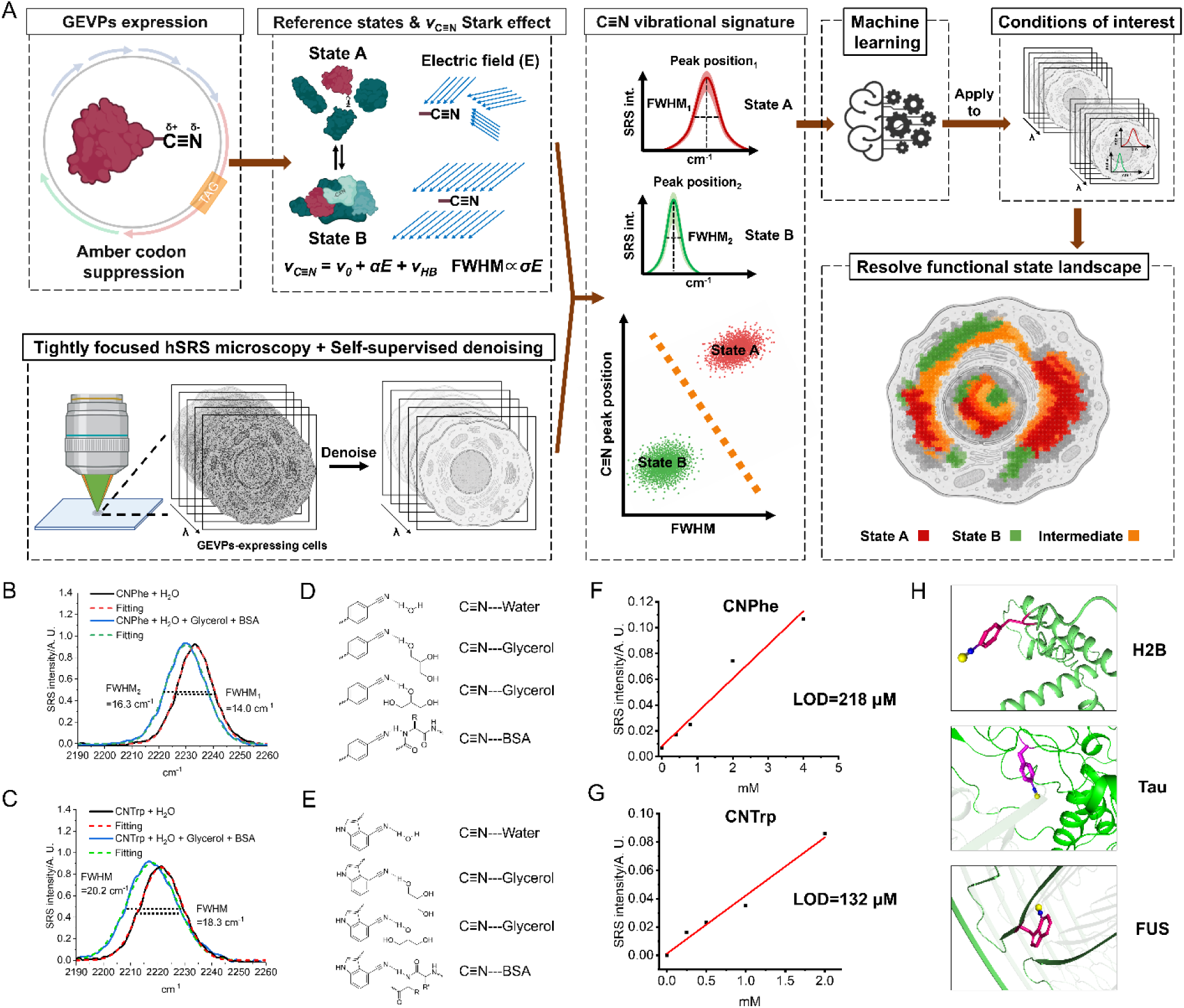
Principle and Design of GEVPs for functional state imaging. **(A)** Schematic illustration of the GEVP and hSRS-based encoding-decoding workflow. α is the linear vibrational Stark tuning rate. σE is the standard deviation of the projected electric field. ν_HB_ is the peak shift caused by hydrogen bonding. **(B)** Physicochemical-state dependence of C≡N peak position and linewidth of CNPhe in water and the solution containing glycerol and BSA. **(C)** Physicochemical-state dependence of C≡N peak position and linewidth of CNTrp in water and the solution containing glycerol and BSA. **(D, E)** Potential intermolecular interactions of CNPhe **(D)** and CNTrp **(E)** with surrounding solution components including water, glycerol, and BSA. **(F)** LOD of CNPhe by hSRS. **(G)** LOD of CNTrp by hSRS. **(H)** Structural models of H2B(18CNPhe), Tau(264CNPhe)-mCherry, and FUS(38CNTrp). The number before CN indicates the position of the unnatural amino acid in the target protein from the N terminal.

After establishing the overall encode-decode workflow, we next examined whether the nitrile vibration faithfully reports changes in the local physicochemical states. Here, we selected two genetically encodable nitrile-bearing amino acids, 4-cyanophenylalanine (CNPhe) and 4-cyanotryptophan (CNTrp), to evaluate the vibrational responses of nitrile reporters. The SRS spectra of CNPhe and CNTrp were measured in aqueous solution and in a more complex environment containing glycerol and bovine serum albumin (BSA) (**Figure 1B** and **1C**). In water, both reporters exhibited narrower C≡N linewidths and higher vibrational frequencies than in the glycerol-BSA solution, consistent with a more homogeneous hydration environment around the nitrile group. In contrast, the solution containing glycerol and BSA produced broader C≡N linewidths and peaks shifting towards lower wavenumber, agreeing with a more heterogeneous system with altered hydration, electrostatic strength, and intermolecular interactions (**Figure 1D** and **1E**). These results show that local physicochemical states can be sensitively encoded into the nitrile frequency and linewidth of both CNPhe and CNTrp, providing the basis for visualizing functional-state landscapes in living organisms.

Because GEVPs may be present at low intracellular concentrations, we next evaluated the detection sensitivity of SRS microscopy toward CNPhe and CNTrp under the tightly focused condition. Serial dilution measurements showed that CNPhe and CNTrp can be robustly detected in aqueous solution after AI-assisted denoising, with a limit of detection (LOD) around 130∼220 μM (**Figure 1F**, **1G** and **Figure S1A**, **S1B**), corresponding to ∼2,700-4,500 nitrile groups within SRS detection volume (see calculation in Supporting Information). In comparison, densely packed protein condensates or aggregates can contain 10^4^-10^5^ protein molecules within the detection volume (see calculation in Supporting Information). Therefore, our method offers sufficient sensitivity for mapping GEVPs-containing assemblies in cellular context.

Next, we designed GEVPs by site-specifically incorporating nitrile-containing noncanonical amino acids into representative biomolecular assemblies (**Figure 1H** and **Figure S1C-E**). As shown in the plasmid maps, for CNPhe incorporation, we used a polyspecific aminoacyl-tRNA synthetase and tRNA pair (**Figure S1F, S1G**) that we previously developed^35^. For CNTrp incorporation in mammalian cells, we adapted the new synthetase-tRNA pair recently reported for CNTrp incorporation in bacteria (**Figure S1H**)^36^, and validated the incorporation into intracellular protein with GFP used as the model (**Figure S1I)**. Histone H2B was selected as a model chromatin protein, with CNPhe incorporated at residue 18, while tau was engineered with CNPhe at residue 264. To explore the applicability of GEVPs to a different nitrile-bearing amino acid, we incorporated CNTrp at residue 38 of FUS N-terminal low-complexity domain (**Figure 1H and Figure S1E**). Residue 18 of histone H2B lies within the flexible N-terminal tail and is positioned near several lysine residues, including K15, K16, and K20, that undergo post-translational modifications associated with chromatin regulation. Histone tails also participate in dynamic DNA and internucleosomal interactions that change with chromatin compaction. In tau, residue 264 is located within the first microtubule-binding repeat (R1), a region involved in tau interactions and capable of undergoing substantial conformational reorganization during pathological assembly (**Figure 1H** and **Figure S1D**). In FUS, residue 38 lies within a well-characterized self-assembly motif in the N-terminal low-complexity domain and has been implicated in early self-association and reversible assembly (**Figure 1H** and **Figure S1E**). We therefore reasoned that vibrational probes positioned at these sites could provide sensitive readouts of changes in the local protein physicochemical state accompanying transitions from less ordered or dispersed states to more compact or assembled states, including pathological protein aggregates.

### Functional States of Chromatin are Encoded in Vibrational Features of GEVPs

Having established the design and principle of GEVPs, we first tested the platform on biomolecular complexes using chromatin as a representative example. Chromatin is a fundamental nucleoprotein complex that organizes the genome and regulates essential cellular processes. Chromatin dynamically transitions between distinct functional states, such as euchromatin and heterochromatin, making chromatin an ideal model for proving the concept of GEVPs.

We first validate the spatial and spectral fidelity of hSRS imaging of GEVPs. Here, HEK293T cells expressing nitrile-containing H2B fused to superfolder GFP (H2B(18CNPhe)-sfGFP) were imaged by hSRS microscopy across the C-H stretching region and the cell-silent window. In order to visualize the intracellular nitrile signal that is substantially weaker than endogenous C-H signals, we used tightly-focused SRS microscopy (**Figure S2A**) for imaging. Compared to the commonly used water immersion objective (1.2 NA), using oil immersion objective with 1.49 NA greatly improved the spatial resolution and signal-to-noise ratio (**Figure S2B-S2D**). The nitrile spectra acquired by hSRS imaging in the cell-silent region were further processed by a data analysis pipeline (**Figure S2E-S2G**) using self-supervised denoising^31^ (**Figure S2F**) and adaptive baseline correction^37^ (**Figure S2G**). Unless otherwise specified, all subsequent imaging data were acquired and processed in the same way.

As shown in **Figure 2A**, the C-H channel provided label-free visualization of cellular morphology. Summation of the processed hSRS images across the C≡N spectral region generated a high-contrast map of H2B(18CNPhe)-sfGFP protein (**Figure 2A**). Because transient transfection does not result in uniform expression across the cell population, untransfected cells were present within the same field of view and hardly exhibited detectable C≡N signal. These cells therefore served as internal negative controls, supporting that the observed C≡N contrast is associated with expression of H2B(18CNPhe)-sfGFP rather than nonspecific cellular background. Interestingly, the region exhibiting strong C≡N signal also showed enhanced C-H intensity compared with the C≡N-negative neighbor (**Figure 2A**). This increased C-H signal is likely associated with overexpression of H2B(18CNPhe)-sfGFP, as the protein contributes additional C-H bonds. SRS spectra extracted from C≡N-positive regions exhibited a distinct peak around 2225 cm^-1^ in cell-silent window (**Figure 2B**), further confirming that the image contrast originated from the genetically incorporated nitrile reporter.

**Figure 2.**
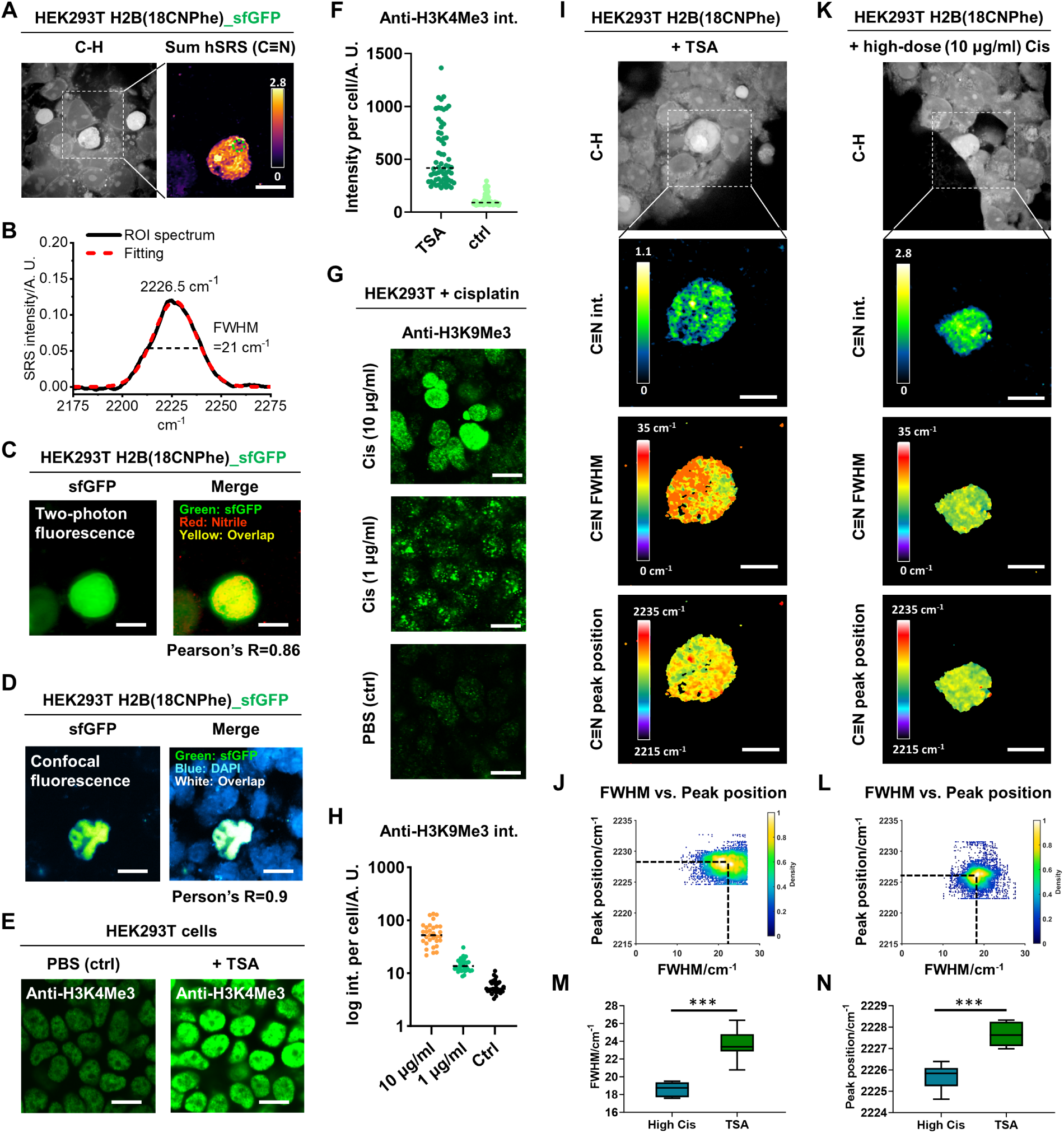
Chromatin functional states are encoded in the nitrile vibrational features of GEVPs. (A) SRS images of H2B(18CNPhe)-sfGFP-expressing HEK293T cells in the C-H and C≡N channels. The summed C≡N image was reconstructed from processed hSRS data. (B) Representative C≡N spectrum extracted from a GEVP-positive nuclear region. (C) Two-photon fluorescence image of sfGFP and colocalization with the C≡N SRS signal in the same field of view. (D) Confocal fluorescence images of H2B(18CNPhe)-sfGFP and DAPI. (E) Immunofluorescence images of H3K4me3 in TSA-free and TSA-treated cells. (F) Quantification of H3K4me3 fluorescence intensity in TSA-free and TSA-treated cells. (G) Immunofluorescence images of H3K9me3 in cells treated with 0, 1, or 10 μg mL⁻¹ cisplatin. (H) Quantification of H3K9me3 fluorescence intensity following cisplatin treatment. Each dot represents one cell (n > 30). (I) SRS images of H2B(18CNPhe)-expressing TSA-treated cells showing C-H intensity, C≡N intensity, C≡N linewidth (FWHM), and peak position. (J) Pixel-wise distribution of C≡N linewidth versus peak position in the TSA-induced decondensed chromatin reference state. (K) SRS images of H2B(18CNPhe)-expressing cells treated with 10 μg mL⁻¹ cisplatin showing C-H intensity, C≡N intensity, C≡N linewidth (FWHM), and peak position. (L) Pixel-wise distribution of C≡N linewidth versus peak position in the cisplatin-induced compact-dominant chromatin reference state. (M, N) Statistics of C≡N linewidth (M) and peak position (N) between decondensed- and compact-dominant chromatin reference states. n > 10 cells. Scale bars, 10 μm.

Two-photon fluorescence imaging of the identical field of view revealed close spatial correlation between sfGFP fluorescence and the C≡N SRS signal (**Figure 2C**), demonstrating that the vibrational reporter faithfully retains the spatial information of the tagged protein. Confocal fluorescence imaging further showed extensive overlap between H2B(18CNPhe)-sfGFP and DAPI-stained DNA within the nucleus (**Figure 2D**). The preserved nuclear localization and association with DNA indicate that site-specific incorporation of CNPhe rarely perturbs the native property of H2B protein, supporting the minimally perturbative nature of GEVPs. To further minimize potential perturbation from fluorescent protein fusion, nitrile-containing H2B without sfGFP was used in all subsequent experiments unless otherwise specified.

With the spatial fidelity confirmed, we then establish the reference states of chromatin using standard protocols and independently validate them using well-characterized biological markers. Trichostatin A (TSA), a histone deacetylase inhibitor widely used to induce histone hyperacetylation and chromatin decondensation^38^, was used to establish a hyperacetylation-induced decondensed chromatin reference state. As a validation, immunofluorescence staining of H3K4me3, a histone modification associated with transcriptionally active chromatin^39^, showed markedly stronger H3K4me3 immunofluorescence in TSA-treated cells compared with the TSA-free control (**Figure 2E**). Quantification of H3K4me3 fluorescence across individual cells confirmed this significant increase (**Figure 2F**). Therefore, TSA-treated cells were defined as the decondensed chromatin reference state, providing a validated C≡N vibrational reference for training the LDA model. Cisplatin, a DNA crosslinker, has been reported to induce chromatin condensation^40,41,42^. To establish a DNA crosslinking-induced compacted chromatin reference state, we tested three cisplatin concentrations (0, 1, and 10 μg mL⁻¹) in cells. To validate the chromatin compaction, the treated cells were then immunostained for H3K9me3, a typical heterochromatin (tightly packed chromatin) marker^43^ (**Figure 2G**). Results show that H3K9me3 fluorescence increased with cisplatin concentration, with 10 μg mL⁻¹ cisplatin producing a markedly higher H3K9me3 signal than those observed in cisplatin-free controls (**Figure 2H**). Therefore, cisplatin at 10 μg mL⁻¹ was used to establish a compacted chromatin reference state, providing another validated C≡N vibrational reference for training the LDA model.

With the decondensed chromatin reference state experimentally defined, TSA-treated cells expressing H2B(18CNPhe) were characterized by hSRS imaging (**Figure 2I**). The C-H channel provided cellular morphology, whereas C≡N intensity mapped the spatial distribution of the GEVP. Pixel-wise Gaussian fitting was further used to generate C≡N linewidth (FWHM) and peak position maps, as described in Methods, revealing the spatial distributions of these vibrational features across individual cells. Plotting C≡N linewidth against peak position of each pixel in the images revealed the two-dimensional vibrational feature of the decondensed chromatin reference state (**Figure 2J**). The compacted chromatin reference state was similarly characterized by hSRS imaging of H2B(18CNPhe) following treatment with 10 μg mL⁻¹ cisplatin (**Figure 2K**). The C-H channel visualized cellular morphology, while C≡N intensity mapped the spatial distribution of GEVP. Pixel-wise Gaussian fitting generated C≡N linewidth and peak position maps across individual cells. Plotting C≡N linewidth against peak position for individual pixels revealed the two-dimensional vibrational feature of the compacted chromatin reference state (**Figure 2L**).

Direct comparison of the two chromatin reference states revealed distinct C≡N vibrational features. The decondensed chromatin state exhibited a significantly broader C≡N linewidth than the compacted chromatin state (**Figure 2M**). In parallel, the C≡N peak position was significantly higher in the decondensed chromatin state (**Figure 2N**). The broader linewidth suggests greater heterogeneity in the molecular interactions experienced by the nitrile reporter on H2B in decondensed chromatin. This interpretation is consistent with a more accessible chromatin organization^44^ that may expose H2B to a wider range of molecular interactions, including transcriptional machineries and RNA. Conversely, the narrower linewidth in compact-state chromatin reflects a more restricted distribution of local environments, consistent with the densely packed and less accessible organization^45^. Together, these results demonstrate that the distinct molecular organization underlying chromatin functional states is encoded into characteristic C≡N vibrational frequency and linewidth. These state-specific vibrational signatures enable machine-learning-based decoding of chromatin functional states (see Methods). Briefly, a linear discriminant analysis model learns the relationship between the two spectroscopic descriptors, C≡N peak position and linewidth, and the corresponding biologically defined reference states. This trained model was subsequently applied to new samples without retraining, allowing pixel-wise vibrational signatures to be decoded into decondensed-like and compact-like chromatin functional states landscape.

### Decoding Functional State Landscape of Chromatin by hSRS Imaging of GEVPs and Linear Discriminant Analysis

We next examined whether the trained LDA model could decode the functional state of GEVP-containing chromatin in cells under new treatment conditions. Drug-free HEK293T cells were first analyzed as a test condition. As shown in **Figure 3A**, hSRS imaging resolved cellular morphology in the C-H channel and the spatial distribution of H2B(18CNPhe) in the C≡N channel. Pixel-wise C≡N spectra were represented in the two-dimensional vibrational feature space defined by linewidth and peak position (**Figure 3B**) and subsequently input into the trained LDA model for state decoding. As shown in **Figure 3C**, the decoded functional-state maps revealed spatially heterogeneous distributions of decondensed-like and compact-like chromatin within individual cells, with the decondensed-like state predominating in drug-free HEK293T cells, reflecting the high transcriptional and biosynthetic activity required to sustain the rapid HEK293T cell growth. Because both states were decoded from the same C≡N reporter signal, the relative representation of each state could be estimated within individual cells from the pixel-wise state-association probabilities.

**Figure 3.**
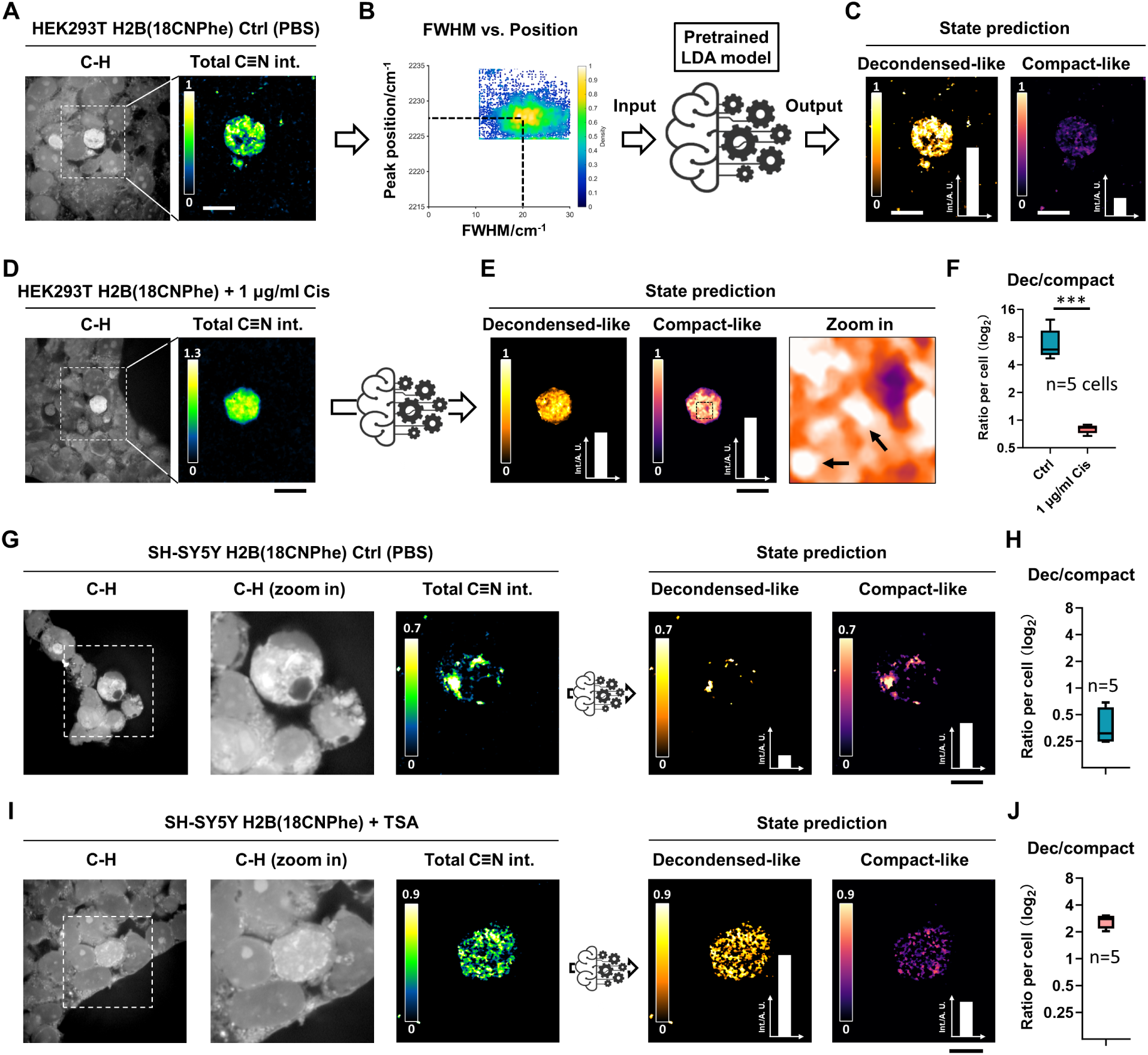
Decoding functional state landscape of chromatin by hSRS imaging of GEVPs and linear discriminant analysis. (A) hSRS images of drug-free HEK293T cells showing cellular morphology in the C-H channel and GEVP localization in the C≡N channel. (B) Pixel-wise distribution of C≡N linewidth (FWHM) versus peak position from drug-free HEK293T cells, used as input to the LDA model established from the chromatin reference states in Figure 2. (C) Decoded decondensed-like and compact-like chromatin functional-state maps of drug-free HEK293T cells. (D) hSRS images of HEK293T cells treated with 1 μg mL⁻¹ cisplatin showing C-H and C≡N signals. (E) Decoded decondensed-like and compact-like chromatin functional-state maps following low-dose cisplatin treatment. (F) Quantification of the ratio of decondensed-like to compact-like state representation in drug-free and 1 μg mL⁻¹ cisplatin-treated HEK293T cells. (G) Decoded chromatin functional-state maps of drug-free SH-SY5Y cells. (H) Statistical analysis of the ratio of decondensed-like to compact-like chromatin state representation in (G). (I) Decoded chromatin functional-state maps of TSA-treated SH-SY5Y cells. (J) Statistical analysis of the ratio of decondensed-like to compact-like chromatin state representation in (I). Scale bars, 10 μm.

The same LDA model was further applied to HEK293T cells treated with lower-dose cisplatin (1 μg mL⁻¹), a condition not included in the reference-state training. Identically, hSRS imaging resolved cellular morphology in the C-H channel and the spatial distribution of H2B(18CNPhe) in the C≡N channel (**Figure 3D**). Pixel-wise C≡N vibrational signatures from these cells were input into the trained LDA model for state decoding. Interestingly, the results revealed a shift toward compact-like chromatin compared with drug-free cells (**Figure 3E**). The zoom-in views of the compact-like map revealed discrete granular structures (**Figure 3E**, indicated by arrows), consistent with the punctate signal observed by immunofluorescence of heterochromatin (**Figure 2G**). Single-cell quantification confirmed that the ratio of decondensed-like to compact-like chromatin state representation significantly decreased after 1 μg mL⁻¹ cisplatin treatment (**Figure 3F**). Notably, the increase in the decoded relative representation of compact-like chromatin after 1 μg mL⁻¹ cisplatin treatment matched the expected response, supporting the predictive fidelity of the GEVP-guided encode-decode framework. These results demonstrate that the LDA model trained on experimentally defined chromatin reference states can decode the spatial landscape of chromatin functional states and estimate the relative representation of chromatin functional states in cells exposed to new treatment conditions.

Because the LDA model only captures the relationship between assembly state and nitrile vibrational signature, the same vibration-to-state relationship should remain applicable across different cell types as long as the assembly composition (type of proteins, biomolecules, etc.) are conserved. Thus, to examine the functional state mapping of GEVPs in a different cellular context, the same LDA model was applied to drug-free SH-SY5Y cells. The mapping results showed that in contrast to HEK293T cells, chromatins in drug-free SH-SY5Y cells were predominantly classified as compact-like state (**Figure 3G** and **3H**), indicating different baseline distributions of chromatin functional states between the two cell types. Interestingly, TSA treatment significantly redistributed the chromatin functional landscape in SH-SY5Y cells toward decondensed-like state (**Figure 3I** and **3J**). The less compacted chromatin is consistent with TSA-induced chromatin decondensation and demonstrates that GEVPs capture stimulus-induced redistribution of chromatin functional states across different cellular contexts. Such a shift in relative representation of chromatin functional states was further supported by immunofluorescence imaging of H3K4me3. As shown in **Figure S3**, H3K4me3 levels were comparable between control and cisplatin-treated SH-SY5Y cells (**Figures S3A, S3B**), whereas TSA treatment markedly increased H3K4me3 levels **(Figures S3C and S3D)**, suggesting an enrichment of euchromatin. Together, these results support the faithful transferability of the GEVP-based functional-state mapping framework across cell types and validate the reliability of the decoded state landscapes.

### Pathological States of Tau Assemblies are Encoded in the Vibrational Features of GEVPs

After the validation with chromatin, we extended the framework to protein aggregates, another important class of biomolecular assemblies. We used tau aggregates as a representative example, because tau protein undergoes progressive transitions from oligomers toward highly ordered fibrillar structures, with distinct pathological properties along the aggregation pathway in tauopathy neurodegenerative disorders including Alzheimer’s disease.^46^ To temporally control tau assembly formation and maturation, Tau(264CNPhe)-mCherry was fused to the light-responsive oligomerization domain Cry2Olig^47^, allowing aggregation to be initiated by blue-light illumination^47^. Thus, the protein is denoted as Tau(264CNPhe)-mCherry-Cry2Olig.

The spatial and spectral fidelity of the genetically encoded tau reporter was first validated in HEK293T cells expressing Tau(264CNPhe)-mCherry-Cry2Olig following 2 h blue LED exposure. The C-H channel provided cellular morphology, whereas summation of the processed hSRS data across the C≡N spectral region generated a high-contrast map of the genetically encoded tau aggregates (**Figure 4A**). Spectra extracted from C≡N-positive regions exhibited a distinct nitrile stretching peak within the cell-silent window, confirming spectroscopic detection of the C≡N reporter (**Figure 4B**). Two-photon fluorescence imaging of mCherry in the identical field of view showed close spatial correspondence with the C≡N SRS signal (**Figure 4C**), confirming the spatial fidelity of hSRS imaging of the genetically encoded tau aggregates.

**Figure 4.**
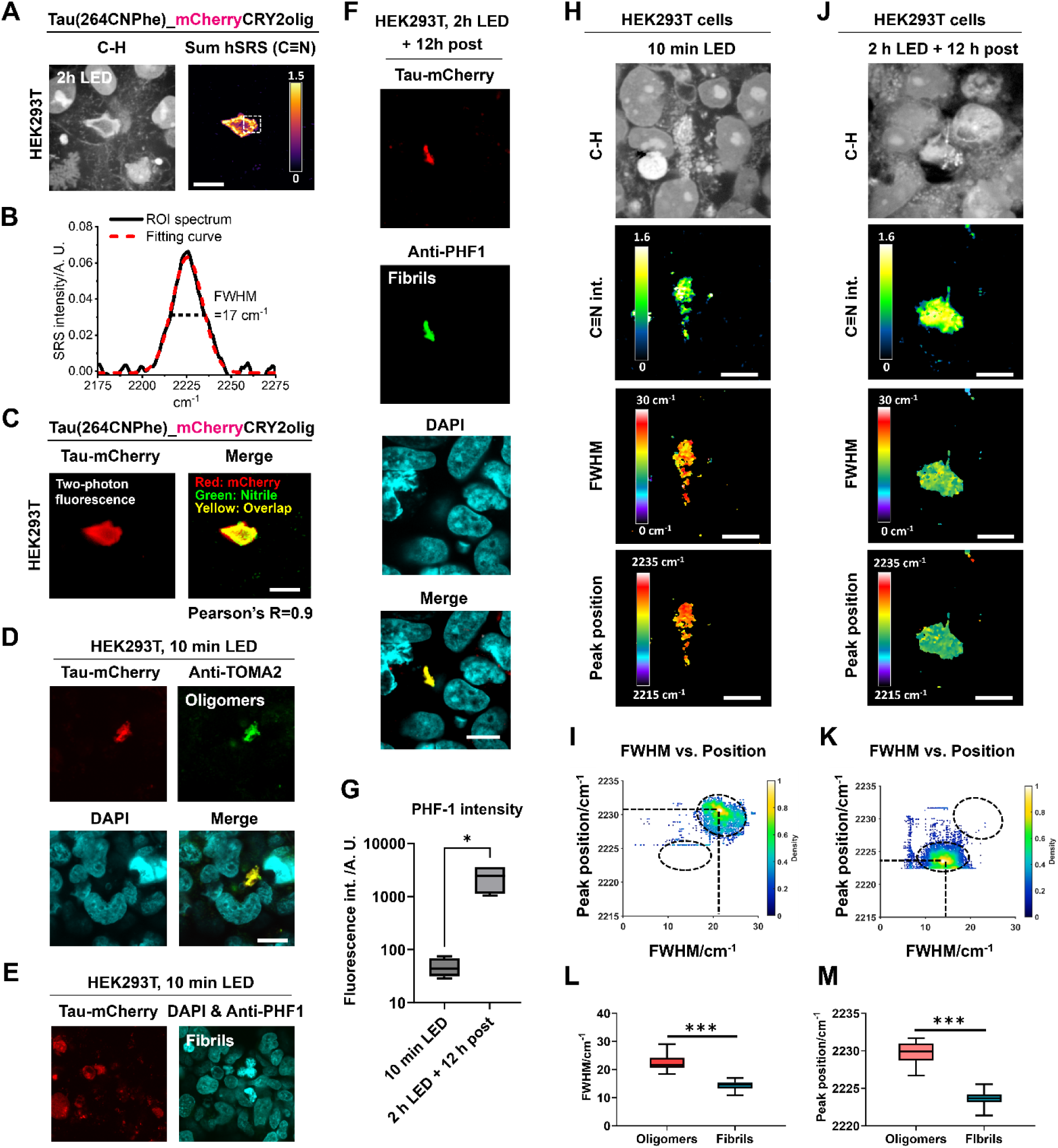
**Pathological state of tau assemblies is encoded in the nitrile vibrational features of GEVPs**. All the cells shown here are transfected with Tau(264CNPhe)-mCherry-Cry2Olig. (A) SRS images of Tau(264CNPhe)-mCherry-Cry2Olig-expressing HEK293T cells. (B) Representative C≡N spectrum extracted from a GEVP-positive tau assembly. (C) Two-photon fluorescence image of mCherry and its spatial overlap with the C≡N SRS signal in the same field of view. (D) Immunofluorescence validation of the oligomer-dominant tau reference state following 10 min of blue-light illumination. (E) PHF1 immunofluorescence under the same 10-min illumination condition. (F) Immunofluorescence validation of the fibril-dominant tau reference state following 2 h of blue-light illumination and 12 h of post-illumination incubation. (G) Quantification of PHF1 fluorescence intensity in fields of view following 10-min illumination or 2-h illumination followed by 12-h post-incubation. (H) hSRS images of the oligomer-dominant reference state showing C-H intensity, C≡N intensity, C≡N linewidth (FWHM), and peak position. (I) Pixel-wise distribution of C≡N linewidth versus peak position in the oligomer-dominant reference state. (J) hSRS images of the fibril-dominant reference state showing C-H intensity, C≡N intensity, C≡N linewidth (FWHM), and peak position. (K) Pixel-wise distribution of C≡N linewidth versus peak position in the fibril-dominant reference state. (L, M) Quantification of C≡N linewidth (L) and peak position (M) between oligomer- and fibril-dominant tau reference states. Scale bars, 10 μm.

Tau reference states were generated by exposing cells to different durations of blue light and independently validated by immunofluorescence using oligomer- and fibril-selective antibodies. Following 10 min of blue-light illumination, tau assemblies showed strong immunoreactivity to TOMA-2, an oligomer-selective antibody^48^ (**Figure 4D**). In contrast, under the same illumination condition, staining with PHF1 antibody recognizing fibril tau epitope^49^ showed little overlap with the tau assemblies (**Figure 4E**), indicating that these early assemblies were predominantly oligomeric rather than fibrillar. Therefore, the 10-min illumination condition was used to develop oligomer-dominant reference state. To establish the fibril-dominant reference state, cells were exposed to blue light (470 nm) for 2 h followed by 12 h of post-illumination incubation to allow further assembly maturation. Under this condition, PHF1 immunofluorescence strongly overlapped with tau assemblies (**Figure 4F**), indicating the formation of abundant fibrillar tau species. Quantification of PHF1 immunofluorescence confirmed that the 2 h illumination followed by another 12 h post incubation exhibit significantly higher PHF1-positive intensity than the 10-min illumination (**Figure 4G**). Conversely, TOMA-2 staining was significantly weaker in cells undergoing the fibril-forming condition than in those after 10 min illumination (**Figures S4C and S4D**). Accordingly, 2 h of illumination followed by 12 h of post-illumination incubation was used to generate the fibril-dominant reference state for tau assembly. Together, these two experimentally defined tau assembly states provide biological ground truths for subsequent LDA model training.

With the oligomer- and fibril-dominant reference states independently established, their corresponding C≡N vibrational signatures were characterized by hSRS imaging. In the 10-min illumination condition, the C-H channel provided cellular morphology, and C≡N intensity mapped the distribution of the genetically encoded tau assemblies (**Figure 4H**). Pixel-wise spectral analysis generated C≡N linewidth map and peak-position map of oligomer-dominant tau assemblies within cells (**Figure 4H**). Plotting C≡N linewidth against peak position further revealed the two-dimensional vibrational feature distribution of the oligomer-dominant reference state (**Figure 4I**). Similarly, the fibril-dominant reference state generated by 2 h of blue-light illumination followed by 12 h of post-incubation was characterized using the same hSRS analysis (**Figure 4J**). C≡N intensity located the tau assemblies, while linewidth map and peak-position map revealed the spatially resolved vibrational features (**Figure 4J**). The corresponding linewidth-peak position distribution (**Figure 4K**) revealed a distinct vibrational signature of the fibril-dominant state. Representative C≡N spectra of the two tau assembly reference states are shown in **Figures S4A and S4B**. Quantitative analysis of individual tau aggregates further revealed significantly broader C≡N linewidths (**Figure 4L**) and higher vibrational frequencies (**Figure 4M**) in the oligomer-dominant state than in the fibril-dominant state. The broader linewidth suggests more heterogeneous molecular interactions in oligomeric tau, consistent with the structural heterogeneity and dynamic organization of tau oligomers^50^. Conversely, the narrower linewidth of fibrillar tau suggests more uniform molecular interactions, consistent with the highly ordered organization of tau fibrils^51^. Interestingly, the FWHM vs. peak position scatter plot of the oligomer- and fibril-dominant states showed minimal overlap (**Figure 4I** and **4K**), indicating that rather than an abrupt transition between oligomer and fibril, an intermediate state of tau assembly likely emerges during aggregation. Thus, LDA-based state decoding was extended to include an intermediate state between the two learned endpoints. Together, these results demonstrate that distinct pathological states of tau assemblies can be encoded in the C≡N vibrational signatures.

### Decoding Functional State Landscape of Tau Assemblies by hSRS imaging of GEVPs and Linear Discriminant Analysis

Having established the LDA model enabling pixel-wise vibrational signatures to be decoded into oligomer-like, intermediate-like, and fibril-like states along the tau aggregation trajectory, the trained model was first applied to HEK293T cells following 1 h of blue-light illumination, a condition not included in the training dataset (**Figure 5A**). The C-H channel provided cellular morphology, whereas C≡N intensity mapped the genetically encoded tau protein. Pixel-wise decoding of C≡N vibrational signatures (**Figure S5A**) revealed the spatial distribution and relative representation of oligomer-like, intermediate-like, and fibril-like states within the tau assemblies in cells (**Figure 5A**). As demonstrated above, GEVP-based functional state mapping is transferable across different cellular contexts. We therefore applied the same LDA model to SH-SY5Y neuroblastoma cells without retraining. Following 2 h of blue-light illumination, the same LDA model also resolved the relative representation of oligomer-like, intermediate-like, and fibril-like states within tau assemblies in SH-SY5Y cells (Figure 5B) based on the vibrational features (**Figure S5B**). The coexistence of different functional states indicates that tau assemblies under these stimulation conditions comprise a heterogeneous functional-state landscape.

**Figure 5.**
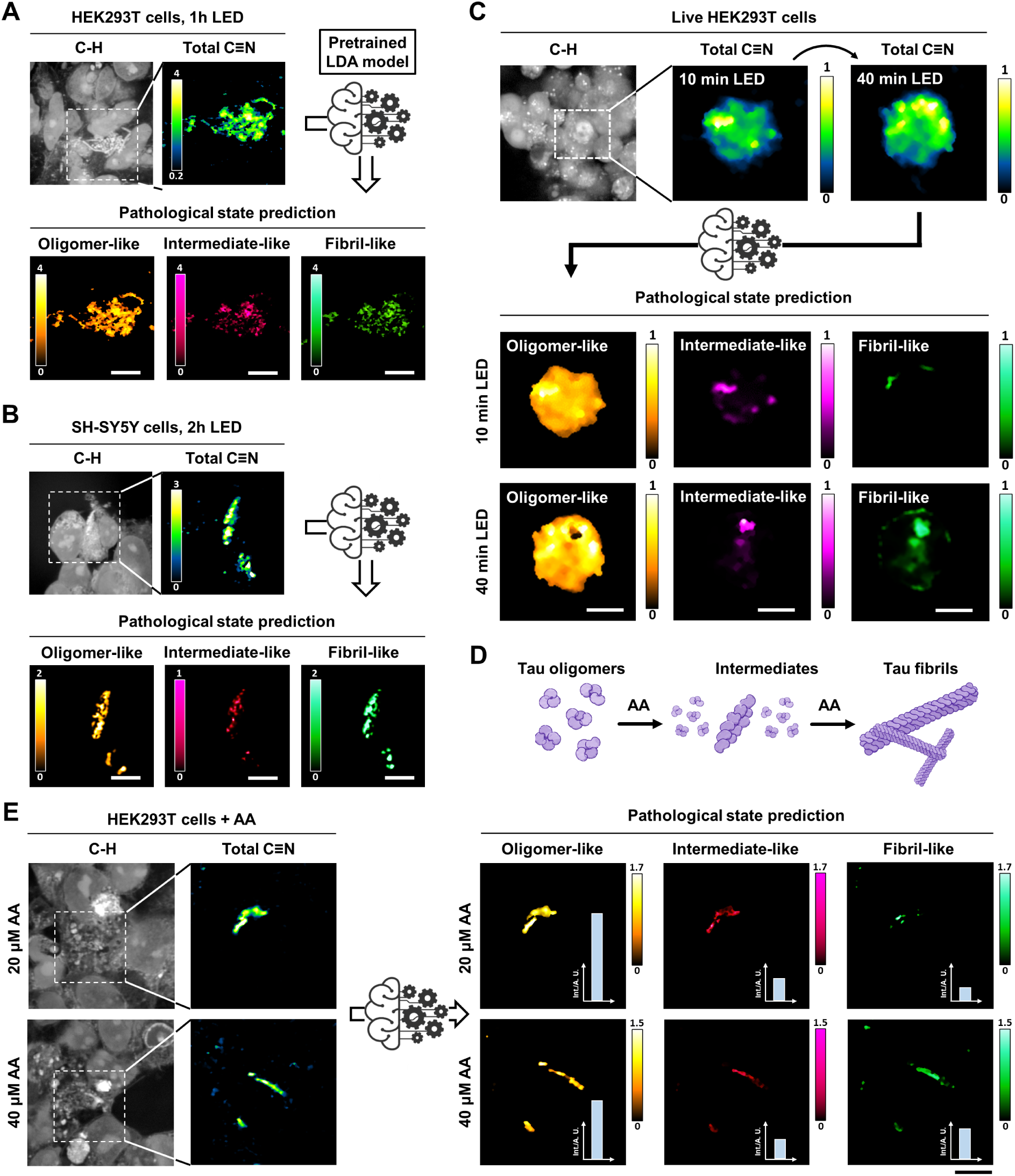
hSRS imaging of GEVPs and linear discriminant analysis reveal continuous functional-state transitions of tau aggregates. All the cells shown here are transfected with Tau(264CNPhe)-mCherry-Cry2Olig. (A) hSRS imaging and functional-state decoding of Tau assemblies in HEK293T cells following 1 h of blue-light illumination. (B) hSRS imaging and functional-state decoding of tau assemblies in SH-SY5Y cells following 2 h of blue-light illumination. (C) Continuous imaging and decoding of tau state transitions in the same living cells during blue-light-induced aggregation from 10 to 40 min. (D) Schematic illustration of arachidonic acid-induced tau aggregation. (E) hSRS imaging and functional-state decoding of Tau assemblies in HEK293T cells following overnight incubation with 20 or 40 μM AA. Bar plots show the relative representation of each decoded functional state, estimated from pixel-wise state-association probabilities. Scale bars, 10 μm.

The ability to trace functional-state transitions was further demonstrated by time-course hSRS imaging of the same living cells during blue-light-induced tau aggregation (**Figure 5C**). During 10-40 min of illumination, the C-H channel monitored cellular morphology, while the C≡N signal tracked tau assemblies. Pixel-wise C≡N vibrational features (**Figure S5C**) were input into the pretrained LDA model to decode the functional-state landscape over time. As shown in **Figure 5C**, the representation of fibril-like state increased with illumination time, accompanied by a shift in the C≡N peak position toward lower wavenumbers and narrower linewidth (**Figure S5C**). These changes reveal a redistribution of tau toward more mature assemblies. These transitions were monitored in the same living cells, demonstrating the ability of GEVPs to dynamically visualize functional-state transitions of biomolecular assemblies.

Beyond light-controlled aggregation, we employed GEVPs to investigate previously unexplored stimuli for intracellular tau aggregation. Arachidonic acid (AA) is a well-established inducer of tau aggregation in vitro (**Figure 5D**).^52^ However, how AA regulates intracellular tau aggregation remains obscure. To examine AA-induced tau aggregation in cells, HEK293T cells expressing Tau(264CNPhe)-mCherry-Cry2Olig were incubated with various concentrations of AA, followed by hSRS imaging in the cell-silent window. Although AA association with tau could influence the local physicochemical environment sensed by the C≡N reporter, this effect appears limited due to the low abundance of AA within tau aggregates, as label-free imaging combined with LASSO-based unmixing^53^ revealed that intracellular AA largely accumulated in lipid droplets, with barely detectable AA signals inside tau assemblies (**Figure S5D, S5E**).

The resulting C≡N vibrational features were then input pixel-wise into the LDA model trained on optogenetically defined tau reference states to decode the functional-state landscape. As shown in **Figure 5E**, these results revealed that the functional state landscape of intracellular tau aggregates is highly sensitive to extracellular AA concentration. At 20 μM AA, the relative representation of the oligomer-like state was highest (∼74.8%), followed by the intermediate-like (∼18.7%) and fibril-like (∼6.5%) states. Increasing the AA concentration to 40 μM markedly increased the relative representation of the fibril-like state (from 6.5% to 22.4%) in cells, whereas the relative representation of the intermediate-like state (∼14.5%) remained comparable to that in cells treated with 20 μM AA. This redistribution of tau aggregate functional states was independently corroborated by PHF1 immunofluorescence, which showed stronger PHF1 signal in the intracellular tau aggregates after 40 μM AA treatment than after 20 μM AA (**Figure S5F, S5G**). These findings reveal a previously unrecognized dose-dependent effect of AA on the induction of intracellular tau aggregation, demonstrating the ability of GEVPs to estimate the relative representation of different tau functional states within individual aggregates and validating the transferability of the LDA model trained on optogenetically defined reference states to AA-induced tau aggregation. Collectively, these results establish GEVPs as a discovery platform for resolving how a protein assembly responds to a given stimulus and how that stimulus modulates assembly state in a more quantitative way.

### hSRS Imaging of GEVPs and Linear Discriminant Analysis Resolve Functional State Transitions of FUS Condensates

Following chromatin and protein aggregates, we extended GEVPs to biomolecular condensates. The low-complexity domain of FUS was selected as a model because of its ability to readily undergo liquid-liquid phase separation (LLPS)^54^. For FUS, we selected CNTrp as the vibrational reporter to examine whether the GEVP strategy could be extended to a different nitrile-bearing amino acid. As shown in **Figure 6A**, hSRS imaging of HEK293T cells expressing nitrile-containing FUS low-complexity domain conjugated to mCherry (FUS(38CNTrp)-mCherry) revealed bulky FUS condensates in C≡N channel, meanwhile the imaging in C-H channel provided cellular morphology (**Figure 6A**). A representative spectrum extracted from the condensate exhibited a distinct C≡N peak (**Figure 6B**). Moreover, the close spatial overlap between the C≡N signal and mCherry fluorescence confirmed the spatial fidelity of GEVP imaging of FUS condensates (**Figure 6C**). Thus, to minimize potential perturbation from fluorescent protein, nitrile-containing FUS low-complexity domain without mCherry (FUS(38CNTrp)) was used in all subsequent experiments unless otherwise specified.

**Figure 6.**
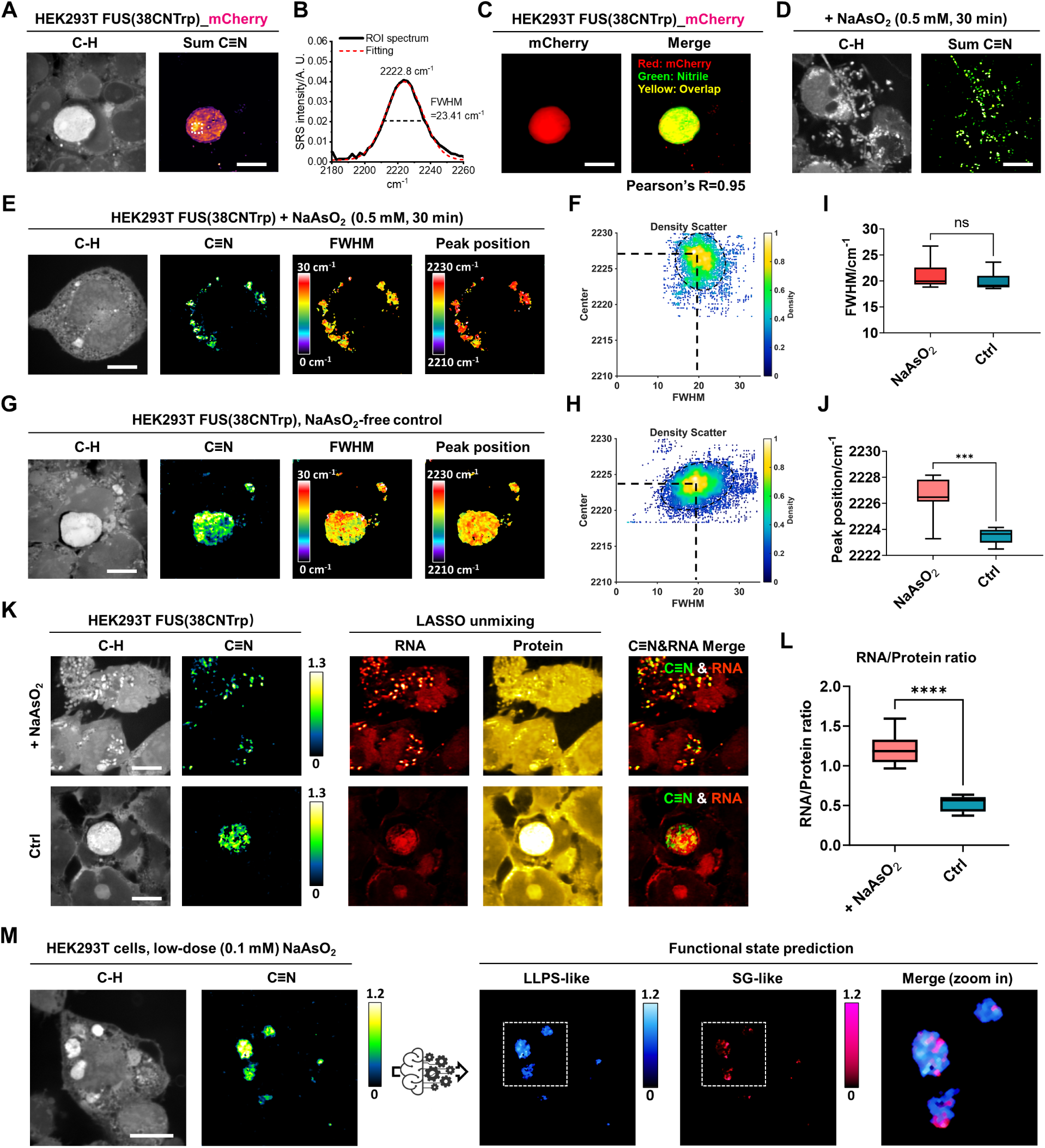
hSRS imaging of GEVPs and linear discriminant analysis reveal the functional state transition of FUS condensates in cells. (A) SRS images of FUS(38CNTrp)-mCherry-expressing HEK293T cells in the C-H and C≡N channels. (B) Representative C≡N spectrum of FUS condensates. (C) Colocalization of C≡N SRS and mCherry fluorescence. (D) NaAsO₂-induced transition of FUS from LLPS condensates to stress granules. (E, F) hSRS images (E) and C≡N linewidth–peak position distribution (F) of the stress-granule reference state. (G, H) hSRS images (G) and C≡N linewidth-peak position distribution (H) of the LLPS reference state. (I, J) Comparison of C≡N linewidth (I) and peak position (J) between the two states. (K) hSRS imaging and LASSO unmixing of protein and RNA in LLPS condensates and stress granules. (L) RNA-to-protein ratio in the two states. (M) GEVP decoding of FUS functional states following low-dose NaAsO₂ treatment in HEK293T cells. Scale bars, 10 μm.

Interestingly, treatment with NaAsO₂ (0.5 mM, 30 min), a condition commonly used to induce stress granules (SGs) formation^55^, redistributed FUS from bulky LLPS condensates into numerous small granule-like structures (**Figure 6D**), likely suggesting the recruitment of FUS into stress granules. To confirm the identity of these structures, we performed immunofluorescence staining against G3BP1, a typical stress granule marker. The results show that NaAsO₂ treatment efficiently induced SGs formation in cells (**Figure S6A**). Notably, G3BP1 immunofluorescence extensively overlaps with C≡N signal within the cells incubated with NaAsO₂ (**Figure S6B**), confirming the recruitment of FUS protein into stress granules upon NaAsO₂ treatment. Therefore, in this work, we used NaAsO₂ treatment (0.5 mM, 30 min) to establish an SG reference state for FUS(38CNTrp) protein for LDA model training. Moreover, condensates formed by FUS(38CNTrp) without stimulation were used to establish the LLPS reference state for LDA model training.

As shown in **Figure 6E-6H**, hSRS imaging of NaAsO₂-treated (**Figure 6E**, **6F**) and drug-free (**Figure 6G**, **6H**) HEK293T cells expressing FUS(38CNTrp) resolved cell morphology via C-H channel, and the spatial distribution of granule-like and LLPS-like FUS condensates, respectively, through C≡N intensity map. Pixel-wise Gaussian fitting of the C≡N spectra generated linewidth and peak-position maps (**Figure 6E, 6G**). Quantitative analysis showed comparable C≡N linewidths between the two states (Figure 6I), whereas the C≡N peak position of nitrile-containing FUS was significantly higher in NaAsO₂-treated group than in the drug-free group (**Figure 6J**), suggesting altered molecular interactions experienced by the C≡N reporter within FUS condensates. These differences were also evident in representative C≡N spectra from both groups (**Figure S6C, S6D**).

To provide the molecular insight associated with this peak shift, we further performed hSRS imaging in the C-H region followed by spectral unmixing of protein and RNA components using LASSO^53^ (**Figure 6K**). The results showed that RNA signals spatially overlapped with the FUS-containing assemblies within cells both in the presence and absence of NaAsO_2_ treatment. Notably, the RNA-to-protein ratio (or RNA density) was significantly higher in stress granules than in LLPS states (**Figure 6L**), consistent with the RNA-rich nature of stress granules. Given the negative-charge nature of RNA and the sensitivity of nitrile frequency to local electric fields, the increased RNA density probably contributes to the observed C≡N peak shift in FUS(38CNTrp) upon stress granule formation.

To investigate how the functional state distributions of FUS evolve during stress granule formation, we next examined cells under a milder stress condition. Application of the pretrained LDA model to HEK293T (**Figure 6M**) cells exposed to a lower NaAsO₂ concentration (0.1 mM) for 30 min resolved coexisting LLPS-like and stress granule (SG)-like FUS condensates within cells. Interestingly, SG-like states mainly localized at the periphery of LLPS-like regions (**Figure 6M** zoom in). Given that FUS is recruited into stress granules upon NaAsO₂ treatment, this state landscape may capture an intermediate stage of FUS recruitment and provide insight into how FUS translocates from LLPS into stress granules. One possible model is that stress granules associate with the surface of LLPS-like FUS condensates, creating an interfacial recruitment zone from which FUS redistributes into stress granules. These results demonstrate that GEVPs can resolve stimulus-induced transition of functional-state landscapes of biomolecular condensates in cells.

### Fluorescent Protein Tags Perturb Molecular Organization in Biomolecular Assemblies

Fluorescent proteins have revolutionized live-cell imaging, yet their relatively large size (∼27 kDa) can potentially perturb intermolecular interactions, molecular packing, and assembly organization. However, whether and to what extent a fluorescent tag perturbs the molecular organization of an assembly is difficult to determine using fluorescence imaging alone. Herein, through GEVPs and hSRS imaging, the condensates formed by tagged and untagged FUS can be compared directly in cells under identical conditions. We therefore compared FUS(38CNTrp) with FUS(38CNTrp)-mCherry in LLPS.

As shown in **Figure 7A** and **7B**, after protein expression, both nitrile-containing FUS and FUS-mCherry proteins readily formed large condensates in cells, indicating that mCherry fusion did not prevent the liquid-liquid phase separation. However, despite their similar condensate morphology, hSRS imaging revealed distinct C≡N vibrational signatures. The mCherry-conjugated FUS condensates exhibited broader C≡N linewidths and a shift of C≡N peak toward lower wavenumbers compared with FUS without mCherry fusion (**Figure 7A** and **7B**). This difference was also evident in the extracted C≡N spectra (**Figure 7C** and **7D**). Quantitative analysis of FWHM and peak position across cells (**Figure 7E** and **7F**) further confirmed such changes in C≡N vibrational signatures. The observation above suggests a different intermolecular packing mode between the LLPS condensates formed by FUS and FUS-mCherry proteins. Following the interpretation established by the vibrational Stark effect, the broader linewidth indicates that compared to FUS condensates, the nitrile reporter within FUS-mCherry condensates experiences a more heterogeneous local physicochemical environment, and the strength of local electric field along nitrile reporter is also altered. Together, these spectroscopic changes provide evidence that mCherry fusion alters the molecular organization within FUS condensates, even though the overall condensate morphology remains similar.

**Figure 7.**
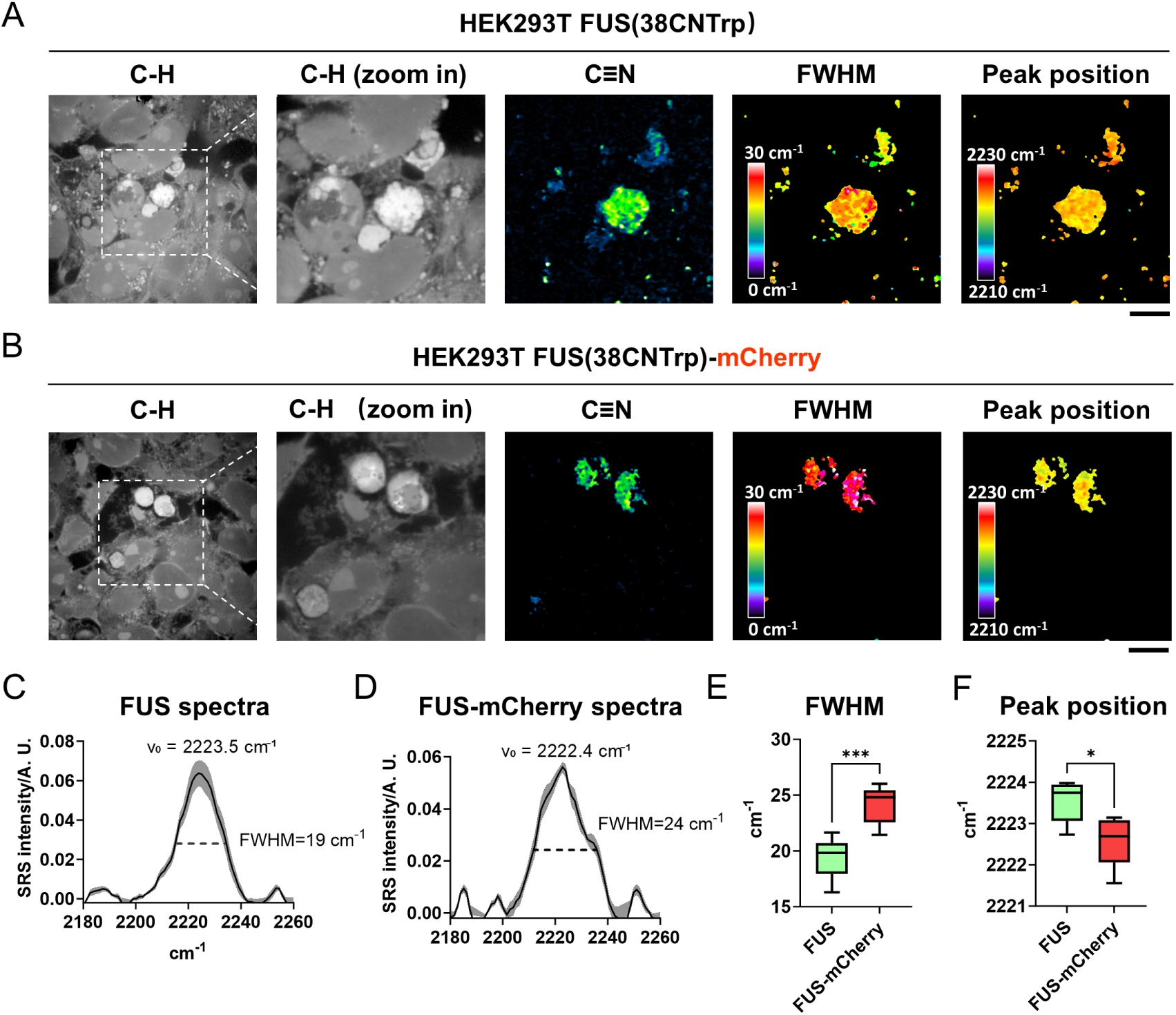
Fluorescent protein tags perturb molecular organization in FUS condensates. (A, B) hSRS images of FUS(38CNTrp) (A) and FUS(38CNTrp)-mCherry (B) condensates showing C-H and C≡N intensity maps, together with linewidth (FWHM), and peak-position maps. (C, D) Representative C≡N spectra of FUS condensates without (C) and with (D) mCherry fusion. (E, F) Quantitative comparison of C≡N linewidth (E) and peak position (F) between FUS and FUS-mCherry condensates. Scale bars, 10 μm.

To examine whether these spectroscopic differences were associated with altered molecular organization, simulation using AlphaFold 3 was performed for FUS condensates with and without mCherry fusion (**Figure S7A** and **S7B**). In the absence of mCherry, the low-complexity domains were arranged in relatively close position, with the chains able to pack against one another (**Figure S7A**). In contrast, fusion of mCherry placed a folded beta-barrel of approximately 27 kDa between neighboring low-complexity domains, and the predicted arrangement became correspondingly more dispersed, with the randomly twisted FUS chains distributed around the fluorescent protein rather than against each other (**Figure S7B**). This predicted disruption of FUS packing is consistent with the observed broader C≡N linewidth, supporting increased molecular heterogeneity upon mCherry fusion. Collectively, these results reveal that fusion of a fluorescent protein can perturb intermolecular packing within biomolecular condensates without noticeable changes in condensate morphology. Importantly, this finding highlights the ability of GEVPs to uncover labeling-induced alterations in assembly organization that conventional fluorescence imaging may overlook.

## DISCUSSION

Biomolecular assemblies regulate cellular physiology through dynamic transitions between functional states that emerge from changes in molecular organization. Here, we developed GEVPs and an encoding-decoding framework to spatially resolve functional-state landscapes of biomolecular assemblies within cells. GEVPs simultaneously provide protein localization and spectroscopic information associated with assembly functional states. We demonstrated this capability across three distinct biological systems, including chromatin, tau aggregates, and FUS condensates, establishing the applicability of GEVPs to different classes of biomolecular assemblies.

A key advantage of GEVPs is the ability to reveal functional-state information beyond molecular localization and abundance. The C≡N vibrational peak position is sensitive to the local physicochemical properties, particularly the electric field experienced by the reporter through the vibrational Stark effect, whereas spectral linewidth provides information about the heterogeneity of local electrical environment. Together, these spectroscopic features provide a multidimensional readout of molecular organization associated with assembly functional states. We note that fluorescence lifetime imaging microscopy (FLIM) can report physicochemical changes in local molecular environments^56^, but fluorescence lifetimes are influenced by multiple photophysical factors, making direct interpretation of assembly functional states challenging. In comparison, GEVPs provide vibrational signatures specifically sensitive to local electric fields that result in features in nitrile vibrational spectra. Through machine learning, these signatures can be associated with biologically defined functional states, enabling spatial distributions of different states to be reconstructed within heterogeneous assemblies. This approach extends vibrational imaging beyond molecular localization and enzyme activity mapping toward the identification of functional states within biomolecular assemblies.

Another important advantage of GEVPs is the minimal size of the genetically encoded vibrational reporter. Compared with fluorescent proteins, which typically have dimensions of several nanometers, the C≡N group introduces only two atoms into the target protein and occupies a substantially smaller molecular volume. This minimal modification reduces the structural burden associated with reporter incorporation, potentially preserving native protein organization and interactions. The importance of minimizing labeling-induced perturbations was highlighted by our observation that mCherry fusion altered the functional-state distribution of FUS condensates. Thus, GEVPs provide an alternative to bulky fluorescent protein tags for investigating assemblies whose organization and functional states may be sensitive to molecular modification.

Beyond identifying individual functional states, GEVPs enable quantitative comparison of coexisting states within heterogeneous biomolecular assemblies. Conventional immunofluorescence typically requires different state-specific antibodies, and fluorescence intensities cannot be directly compared because of differences in antibody affinity, epitope accessibility, labeling efficiency, and steric accessibility. In contrast, GEVPs use the same vibrational reporter to encode different functional states through characteristic spectroscopic profiles. This common reporter, combined with reference-guided machine learning, enables the relative representation and spatial distributions of different functional states to be estimated within individual assemblies. Such information is particularly valuable for understanding assembly-state heterogeneity and tracking changes in functional-state distributions in response to cellular perturbations.

GEVPs offer not only a means of characterizing known assembly states, but also opportunities for biological discovery. In this study, GEVPs revealed previously unrecognized dose-dependent changes in intracellular tau aggregation induced by arachidonic acid and identified perturbations of FUS condensation associated with mCherry fusion. These findings demonstrate how functional-state mapping can uncover biological responses and labeling-induced alterations that may be overlooked by conventional imaging. More broadly, this capability could enable researchers to investigate how changes in molecular organization contribute to cellular regulation and disease progression, particularly in biological processes involving dynamic and heterogeneous protein assemblies.

Previous work^57^ has reported genetically encoded vibrational reporters based on C≡C bonds to visualize protein localization through characteristic Raman signals. However, the C≡C vibrational peak is not sensitive to the local environment. In comparison, nitrile-based stimulated Raman Stark spectroscopy offers a new route to decode the states of proteins. A LOD on the level of 200 μM is achieved in this study. Rather than using vibrational signatures solely for protein localization, GEVPs exploit the sensitivity of C≡N to local physicochemical characteristics to encode functional-state information. This conceptual advance establishes a foundation for chemical bond-based functional imaging, with potential applications extending to transcriptional complexes, cytoskeletal assemblies, membrane-associated signaling complexes, and other dynamic biomolecular assemblies.

Together, GEVPs extend genetically encoded molecular imaging beyond localization and abundance to the spatial characterization of assembly functional states. By integrating minimally perturbative vibrational reporters, hyperspectral SRS microscopy, and reference-guided machine learning, this framework provides access to a complementary dimension of biological information. Applying GEVPs to diverse biomolecular assemblies may enable new discoveries into how molecular organization governs cellular function, how functional-state heterogeneity evolves under physiological and pathological conditions, and how these processes contribute to disease.

### Limitations of the study

Detection sensitivity remains a major limitation of GEVPs compared with fluorescent proteins. Using tightly focused hyperspectral SRS microscopy, we achieved a detection limit sufficient for mapping protein-enriched assemblies. However, this sensitivity limits applications to freely diffusing proteins. Future improvements could arise from nitrile-bearing probes designed for electronic pre-resonance enhancement^58,59^, building on our recent development of visible SRS nanoscopy^60^. Recently developed stimulated Raman photothermal (SRP) microscopy^61^ could further improve the detection sensitivity. In parallel, mid-infrared photothermal microscopy offers another way for highly sensitive vibrational imaging in the silent window^62^. Together, these advances will extend GEVP imaging beyond concentrated assemblies to more dispersed intracellular proteins.

## RESOURCE AVAILABILITY

### Lead contact

Requests for further information and resources should be directed to and will be fulfilled by the lead contact.

### Materials availability

- Plasmids generated in this study will be made available on request, but we may require a payment and/or a completed materials transfer agreement if there is potential for commercial application.

### Data and code availability

- All original code is available in this paper’s supplemental information.
- Any additional information required to reanalyze the data reported in this paper is available from the lead contact upon request.

## ACKNOWLEDGMENTS

The work is supported by R35 GM136223 and R33 CA287046 to JXC; R01EB033172, and R01AG077773 to H.A.; NIH/NIA R01AG091577, R56AG092803 and Cure Alzheimer’s Fund to L.J.

## AUTHOR CONTRIBUTIONS

H.H. and J.-X.C. developed the concept of GEVPs. H.H. and Y.S. performed the major experiments, and Z.L. contributed to plasmid design and construction, protein expression validation, and protein mass spectrometry analysis. J.Z. constructed plasmids and validated the incorporation of unnatural amino acids. H.H., Y.S., and Z.L. contributed equally to this work. G.D. developed the Gaussian pixel-wise fitting code and denoising method. G.A.A. and M.Z. assisted with plasmid amplification. D.D. and M.L. contributed to optical system development, and H.L. assisted with the development of tight-focusing optics. X.T. assisted with DNA transfection. L.J. contributed to biological experimental design, opto-Tau and FUS plasmid construction, and provided resources. H.A. provided guidance for Z.L.’s experiments and supplied resources, and contributed to plasmid design and provided resources. J.-X.C. acquired funding and provided resources.

## DECLARATION OF GENERATIVE AI AND AI-ASSISTED TECHNOLOGIES IN THE WRITING PROCESS

During the preparation of this work, the authors used ChatGPT for grammar checks. After using this tool or service, the authors reviewed and edited the content as needed and take full responsibility for the content of the publication.

## SUPPLEMENTAL INFORMATION

Supplemental Figures S1–S7

Code: LDA model, pixel-wise Gaussian fitting

## STAR★METHODS

### KEY RESOURCES TABLE

| **REAGENT OR RESOURCE** | **SOURCE** | **IDENTIFIER** |
|---|---|---|
| **Antibodies** |  |  |
| Tri-Methyl-Histone H3 (Lys4) (C42D8) Rabbit mAb | Cell Signaling Technology | Cat# 9751 (9751S); RRID: AB_2616028 |
| Tri-Methyl-Histone H3 (Lys9) (D4W1U) Rabbit mAb | Cell Signaling Technology | Cat# 13969T; RRID: AB_2798355 |
| TOMA-2 tau oligomer-selective antibody | Gift from Dr. Rakez Kayed’s lab at UTMB to Dr. Lulu Jiang’s lab at UVA | **TOMA-2** |
| PHF1 tau antibody, mouse monoclonal | Provided by the Feinstein Institutes for Medical Research to Dr. Lulu Jiang’s lab at UVA | **Cat# PHF1; RRID: AB_2315150** |
| G3BP1 (E9G1M) Rabbit Monoclonal Antibody |  |  |
| Anti-Rabbit IgG (H+L), F(ab′)<sub>2</sub> Fragment, Alexa Fluor 488 conjugate | Cell Signaling Technology | Cat# 4412 / 4412S; RRID: AB_1904025 |
| Anti-Mouse IgG (H+L), F(ab′)<sub>2</sub> Fragment, Alexa Fluor 488 conjugate | Cell Signaling Technology | Cat# 4408 / 4408S; RRID: AB_10694704 |
| **Bacterial and virus strains** |  |  |
| One Shot Stbl3 Chemically Competent Escherichia coli | Invitrogen (Thermo Fisher Scientific) | Cat# C737303; 21 × 50 µL tubes |
| **Biological samples** |  |  |
|  | — | — |
| **Chemicals, peptides, and recombinant proteins** |  |  |
| 4-Cyano-L-phenylalanine (CNPhe) | Chem-Impex International | Cat# 04110; 1 g; CAS 104531-20-6; purity ≥99% (Chiral HPLC; manufacturer specification) |
| 4-Cyano-L-tryptophan (CNTrp) | AChemBlock (via Sigma-Aldrich) | Cat# ADVH9873309C-1G; CAS 1132749-42-8; purity 95% (manufacturer specification) |
| Polyethyleneimine (PEI) transfection reagent |  |  |
| Opti-MEM Reduced Serum Medium | Gibco | Cat# 31985062; 100 mL |
| Dulbecco's Modified Eagle Medium (DMEM), high glucose | Gibco | Cat# 11965092; 500 mL |
| DMEM/F-12 medium | Gibco | Cat# 11320033; 500 mL |
| Fetal bovine serum (FBS), Value | Gibco | Cat# A5256701; 500 mL; not heat-inactivated; not gamma-irradiated |
| Penicillin-Streptomycin (10,000 U/mL) |  |  |
| Trichostatin A (TSA) | MedChemExpress | Cat# HY-15144; CAS 58880-19-6 |
| Cisplatin (cis-Diammineplatinum(II) dichloride), ≥98% (HPLC) | Sigma-Aldrich (Calbiochem) | Cat# 232120-50MG; CAS 15663-27-1 |
| Arachidonic acid (AA), ≥95% (GC) | Sigma-Aldrich | Cat# 10931 |
| Sodium (meta)arsenite (NaAsO<sub>2</sub>), ≥90% | Sigma-Aldrich | Cat# S7400-100G; CAS 7784-46-5 |
| Deuterated dimethyl sulfoxide (DMSO-d6) |  |  |
| 10% neutral buffered formalin | Epredia (via Fisher Scientific) | Cat# 5735; 5 L |
| Triton X-100, BioXtra | Sigma-Aldrich | Cat# T9284-500ML; 500 mL |
| Bovine serum albumin (BSA), lyophilized powder, essentially protease-free, ≥98% (agarose gel electrophoresis) | Sigma-Aldrich | Cat# A4737-100G; 100 g |
| Tween-20 (Polysorbate 20) | MedChemExpress | Cat# HY-141415; 500 mL; CAS 9005-64-5 |
| DAPI Staining Solution |  |  |
| Phosphate-buffered saline (PBS), 1×, pH 7.4 | Gibco | Cat# 10010023; 500 mL |
| Glycerol, BioUltra, molecular biology grade, anhydrous, ≥99.5% (GC) | Sigma-Aldrich | Cat# 49767-250ML |
| **Critical commercial assays** |  |  |
|  | — | — |
| **Deposited data** |  |  |
| Raw and processed hyperspectral SRS datasets underlying this study | **Zenodo** | **DOI:** |
| Source data underlying quantitative figures |  | **DOI:** |
| **Experimental models: Cell lines** |  |  |
| HEK293T / 293T | ATCC | Cat# CRL-3216; RRID: CVCL_0063 |
| SH-SY5Y |  |  |
| **Experimental models: Organisms/strains** |  |  |
|  | — | — |
| **Oligonucleotides** |  |  |
| Primers/oligonucleotides used to generate H2B GEVP constructs | This paper; University of Virginia collaborators |  |
| Primers/oligonucleotides used to generate Tau GEVP constructs |  |  |
| Primers/oligonucleotides used to generate FUS GEVP constructs | This paper; University of Virginia collaborators |  |
| Primers/oligonucleotides used to generate G1 synthetase/tRNA machinery | This paper; University of Virginia collaborators |  |
| **Recombinant DNA** |  |  |
| pMAH-AIO-H2B-V18TAG-sfGFP | This paper; University of Virginia collaborators | Will be deposited with Addgene |
| pMAH-AIO-H2B-V18TAG-IRES-sfGFP |  |  |
| pMAH-AIO-Tau(264TAG)-mCherry-Cry2Olig | This paper; University of Virginia collaborators | Will be deposited with Addgene |
| pcDNA3-FUS Nterm(38TGA)-IRES-sfGFP | This paper; University of Virginia collaborators | Will be deposited with Addgene |
| pcDNA3-FUS Nterm(38TGA)-mCherry | This paper; University of Virginia collaborators | Will be deposited with Addgene |
| pMAH-CNTrp | This paper; University of Virginia collaborators | Will be deposited with Addgene |
| **Software and algorithms** |  |  |
| Self-Permutation Noise2Noise Denoiser (SPEND) | Ding et al., 2025, Newton, Ref. 31 | Paper DOI: 10.1016/j.newton.2025.100195; code: buchenglab/SPEND |
| TensorFlow | Google |  |
| Asymmetrically reweighted penalized least-squares (arPLS) baseline correction | Baek et al., Ref. 37 | **MATLAB implementation** |
| Lorentzian-Gaussian spectral fitting and C≡N peak/FWHM mapping code | This paper | **Python** |

### EXPERIMENTAL MODEL AND STUDY PARTICIPANT DETAILS

#### METHOD DETAILS

##### Cell cultures

HEK293T and SH-SY5Y cells were cultured under standard cell culture conditions at 37 °C in a humidified atmosphere containing 5% CO₂. HEK293T cells were maintained in Dulbecco’s modified Eagle’s medium (DMEM) supplemented with 10% fetal bovine serum (FBS) and 1% penicillin–streptomycin. SH-SY5Y cells were maintained in DMEM/F-12 medium supplemented with 10% FBS and 1% penicillin–streptomycin. Cells were routinely passaged upon reaching approximately 70-90% confluency. For imaging experiments, cells were seeded onto glass-bottom dishes at an appropriate density and cultured overnight to allow cell attachment before transfection or the indicated functional-state perturbations. Cells were maintained under the same culture conditions unless otherwise specified.

##### Plasmid construction

All constructs were generated by Gibson assembly and verified by Sanger sequencing. In general, vector backbones were linearized by restriction digestion, and inserts were amplified by PCR. Amber (TAG) or opal (TGA) codons were introduced at selected positions in the genes of interest for site-specific incorporation of noncanonical amino acids. pMAH-AIO-H2B(V18TAG)-sfGFP was generated by adding an H2B(V18TAG)-sfGFP expression cassette driven by the CMV promoter to pMAH-POLY (Addgene plasmid #64915). This all-in-one (AIO) plasmid contains the gene encoding a polyspecific aminoacyl-tRNA synthetase, four copies of its cognate amber suppressor tRNA gene, and the coding sequence for an H2B–sfGFP fusion in which the Val18 codon of H2B was replaced with TAG. When the culture medium was supplemented with CNPhe, this construct enabled site-specific incorporation of CNPhe at position 18 of H2B. To generate pMAH-AIO-H2B(V18TAG)-IRES-sfGFP, the fusion cassette was modified to express H2B(V18TAG) and sfGFP as separate proteins, with sfGFP translation initiated from an internal ribosome entry site (IRES). To generate pMAH-AIO-Tau(S264TAG)-mCherry-Cry2olig, the H2B(V18TAG)-sfGFP coding sequence was replaced with the OptoTau coding sequence (Tau–mCherry–Cry2olig), and the Ser264 codon of Tau was replaced with TAG. The constructs for expressing CNTrp-labeled FUS proteins were assembled in pcDNA3 linearized with HindIII and XhoI. Both constructs encode the FUS N-terminal domain (residues 1–213) with TGA at codon 38. In pcDNA3-FUS-Nterm(38TGA)-IRES-sfGFP, an IRES downstream of the FUS coding sequence directs translation of sfGFP as a separate protein. In pcDNA3-FUS-Nterm(38TGA)-mCherry, mCherry is fused directly to the C-terminus of the FUS fragment. pMAH-CNTrp was constructed to express an orthogonal aminoacyl-tRNA synthetase and its cognate opal suppressor tRNA. The gene encoding the G1 aminoacyl-tRNA synthetase (G1RS) was chemically synthesized and placed under the control of the CMV promoter, and the G1 tRNA gene was placed under the control of the U6 promoter. When pMAH-CNTrp was coexpressed with either FUS construct in cells cultured in medium supplemented with CNTrp, the G1RS/tRNA pair enabled site-specific incorporation of CNTrp at position 38 of FUS.

##### Transient transfection

Genetically encoded vibrational proteins were generated by site-specific incorporation of nitrile-containing noncanonical amino acids using genetic code expansion. CNPhe was incorporated into H2B and Tau to generate H2B(18CNPhe) and Tau(264CNPhe)-mCherry-Cry2Olig, respectively, whereas CNTrp was incorporated into FUS to generate FUS(38CNTrp). Fluorescent-protein fusion constructs were used where indicated. These incorporation sites correspond to those described in the main text. For the H2B and Tau systems, the GEVP expression cassette and the corresponding noncanonical-amino-acid incorporation machinery were encoded on the same plasmid. For the FUS system, the FUS GEVP construct and the noncanonical-amino-acid incorporation machinery were encoded on separate plasmids and co-transfected. Complete plasmid maps and sequences will be provided as SnapGene files in the Supplementary Information. For transient expression, cells were seeded 24 h before transfection and transfected at approximately 80% confluency using a premixed polyethyleneimine (PEI) transfection reagent (MedChemExpress, [Cat. No.: HY-K2014]). Plasmid DNA and PEI were diluted in Opti-MEM (Gibco) at a DNA:PEI mass ratio of 1:3. The DNA–PEI mixture was incubated for 20 min at room temperature before addition to the cells. For H2B- and Tau-expressing cells, CNPhe was added to the culture medium at a final concentration of 10 µM. For FUS-expressing cells, CNTrp was added at a final concentration of 10 µM. The corresponding noncanonical amino acid was maintained continuously in the culture medium for the entire 48-h expression period. Cells were used for subsequent experiments 48 h after transfection. All unnatural amino acids were purchased from Sigma Aldrich.

##### Protein Expression, purification and LC-MS Analysis

Two dishes of HEK293T cells were co-transfected with pMAH-CNTrp and pcDNA3-GFP-His6 and supplemented with 2 mM CNTrp. After overnight incubation, the culture medium was replaced with fresh medium containing 2 mM CNTrp, and cells were cultured for an additional 2 days. Cells were harvested and lysed in RIPA buffer (Thermo Fisher Scientific, Cat. No. AAJ63306AK) supplemented with protease inhibitor cocktail (Thermo Fisher Scientific, Cat. No. PI87785). His6-tagged GFP proteins were purified from clarified cell lysates using Ni-NTA agarose. Following desalting, the purified protein samples were analyzed by LC–MS using a Waters LC system equipped with a Discovery® BIO Wide Pore C5-5 column (10 cm × 4.6 mm, 5 µm; Supelco Analytical) coupled to a Waters SQ Detector 2 single-quadrupole mass spectrometer. Chromatographic separation was performed at a flow rate of 0.5mL/min using water as mobile phase A and acetonitrile as mobile phase B with the following 30-min gradient: 0-2 min, 80% A; 2-8 min, 80-40% A; 8-23 min, 40-10% A; 23-27 min, 10% A; 27-28 min, 10-0% A; and 28-30 min, 0% A. Mass spectra were acquired in positive electrospray ionization (ESI) mode. The resulting mass spectra were deconvoluted using MagTran software.

##### Induction of tau assembly states

Tau assembly states were induced in cells expressing Tau(264CNPhe)-mCherry-Cry2Olig using blue-light-triggered Cry2Olig clustering. Cells were illuminated with a 470-nm blue LED in the cell-culture incubator for the indicated durations. For generation of the oligomer-dominant reference state, cells were exposed to blue light for 10 min and subsequently analyzed by SRS imaging or immunofluorescence. Tau oligomer formation under this condition was independently validated by TOMA-2 immunostaining, whereas PHF1 immunoreactivity remained low. For generation of the fibril-dominant reference state, cells were illuminated for 2 h and then returned to normal culture conditions for an additional 12 h before analysis. Strong PHF1 immunoreactivity under this condition was used to independently validate the fibril-dominant tau state. These two conditions were used as biological reference states for subsequent vibrational-state decoding. For intermediate aggregation conditions, HEK293T cells were analyzed after 1 h of blue-light illumination and SH-SY5Y cells after 2 h of illumination. For continuous live-cell measurements, the same cells were imaged at the indicated time points during blue-light-induced aggregation. For chemically induced tau aggregation, cells were incubated with 20 or 40 µM arachidonic acid overnight before hSRS imaging and functional-state decoding.

##### Raman-shift calibration for cell-silent-region imaging

Immediately before each hyperspectral SRS acquisition in the cell-silent region, the Raman-shift axis was calibrated using deuterated dimethyl sulfoxide (DMSO-d6). DMSO-d6 was measured using the same pump–Stokes configuration used for cellular imaging. Two characteristic DMSO-d6 Raman bands at 2133 and 2256 cm⁻¹ were used as spectral references. The temporal-delay positions corresponding to these two peaks were aligned to their known Raman shifts, and the relationship between pump–Stokes delay and Raman shift was recalibrated accordingly. This two-point calibration was performed before each imaging experiment to compensate for spectral drift of the spectral-focusing system and to ensure reproducible measurement of C≡N peak positions across datasets.

##### Self-supervised denoising and hyperspectral SRS data processing

Hyperspectral SRS datasets acquired in the cell-silent region were denoised using the Self-Permutation Noise2Noise Denoiser (SPEND)31, following the same network architecture and training strategy used in our previous study. SPEND was implemented using a four-layer U-Net architecture in TensorFlow. The network was trained using three independent hyperspectral datasets. Spatial augmentation using rotations and flips was applied to each dataset, resulting in a four-fold expansion and a total of 12 hyperspectral stacks used for training. Training and inference were performed on an NVIDIA RTX 4090 GPU. Following SPEND denoising, hyperspectral spectra were baseline-corrected using the asymmetrically reweighted penalized least-squares (arPLS) algorithm. Pixel-wise spectra in the nitrile region were then fitted using a composite spectral model consisting of a Lorentzian function for the C≡N vibrational band and a Gaussian function for the cross-phase modulation (XPM) background. The fitted Lorentzian component was used to determine the C≡N peak position and full width at half maximum (FWHM) at each pixel. The total C≡N intensity image was reconstructed from the processed hyperspectral data by summing the C≡N spectral signal over the nitrile region. Peak-position and FWHM maps were subsequently generated on a pixel-by-pixel basis and used as spectroscopic inputs for functional-state analysis.

##### Immunofluorescence staining

Cells subjected to the indicated functional-state perturbations were prepared in parallel for immunofluorescence validation. Cells were washed with PBS and fixed with 4% paraformaldehyde in PBS for 15 min at room temperature. Following fixation, cells were washed three times with PBS and permeabilized with 0.2% Triton X-100 for 20 min. Cells were then blocked for 1 h with 1% bovine serum albumin (BSA) in 0.2% Tween-containing buffer. Cells were incubated with the indicated primary antibodies in blocking buffer at 4 °C overnight, washed with PBS, and subsequently incubated with the appropriate fluorescent secondary antibodies for 2 h at room temperature in the dark. Nuclei were counterstained with DAPI where indicated. Samples within each experimental comparison were acquired using identical fluorescence-imaging settings. Chromatin functional states were independently validated using anti-H3K4me3 and anti-H3K9me3 antibodies (Cell Signaling). H3K4me3 staining was used to validate the TSA-induced decondensed state, whereas H3K9me3 staining was used to validate cisplatin-induced heterochromatin. Tau assembly states were validated using the oligomer-selective TOMA-2 antibody and PHF1. TOMA-2 staining was used to validate the early oligomer-dominant state generated by 10 min of blue-light illumination, whereas PHF1 staining was used to validate the fibril-dominant state generated by 2 h of illumination followed by 12 h of post-illumination incubation. FUS recruitment into stress granules following sodium arsenite treatment was independently validated by immunofluorescence staining against G3BP1 (Cell Signaling).

##### Hyperspectral stimulated Raman scattering microscopy

Hyperspectral stimulated Raman scattering (hSRS) imaging was performed using a lab-built spectral-focusing SRS microscope based on our previously reported system. An 80-MHz femtosecond laser (Insight DeepSee+, Spectra-Physics) generated two synchronized beams consisting of a wavelength-tunable pump beam and a fixed 1040-nm Stokes beam. The Stokes beam was intensity-modulated at 2.5 MHz using an acousto-optic modulator (1205-C, Isomet) and chirped using a 15-cm SF57 glass rod (Schott). After spatial combination, the pump and Stokes beams were further chirped to picosecond pulse durations. A motorized linear delay stage controlled the relative temporal delay between the two beams for spectral-focusing SRS imaging, and a two-dimensional galvanometric scanner (GVS102, Thorlabs) was used for beam scanning. For imaging of C≡N reporters in the cell-silent region, the pump wavelength was set to 847 nm and the Stokes wavelength to 1040 nm. Hyperspectral datasets spanning 2100-2300 cm⁻¹ were acquired by scanning the pump-Stokes temporal delay. Each hyperspectral stack consisted of 120 spectral frames, with each image containing 600 × 600 pixels. For label-free visualization of cellular morphology, single-frequency C-H SRS images were acquired using an 801-nm pump beam and the 1040-nm Stokes beam, corresponding to approximately 2985 cm⁻¹. Live-cell imaging was performed using a 60× water-immersion objective (NA = 1.2, UPlanApo/IR, Olympus), with pump and Stokes powers of approximately 30 and 100 mW at the sample, respectively. Fixed-cell imaging was performed using a 100× oil-immersion objective (NA = 1.49, Olympus), with pump and Stokes powers of approximately 50 and 200 mW, respectively. The field of view was approximately 38 × 38 µm², the pixel dwell time was 10 µs, and the lock-in amplifier time constant was 3 µs. After interaction with the sample, the transmitted pump beam was detected using a photodiode (S3994-01, Hamamatsu) following rejection of the Stokes beam. The stimulated Raman loss signal was demodulated using a lock-in amplifier (UHFLI, Zurich Instruments).

##### Encode-decode framework for generating functional state landscapes

An LDA model was trained using pixel-wise C≡N peak position and full width at half maximum (FWHM) maps acquired from biologically defined reference states. The resulting model established a relationship between vibrational features and assembly functional states. For samples subjected to new treatment conditions, the corresponding peak position and FWHM maps were input into the pretrained model to classify each pixel and generate spatially resolved functional-state maps without retraining. The MATLAB code used for model training and decoding is provided in the Supplementary Information.

### QUANTIFICATION AND STATISTICAL ANALYSIS

Statistical analysis was performed using GraphPad Prism and Origin. Quantitative data are presented as mean ± standard deviation (SD). Statistical significance between two groups was assessed using a two-tailed, unpaired Student’s t-test. Cells were randomly selected for analysis, with at least five cells analyzed per group (n ≥ 5). P value below 0.05 was considered statistically significant. Statistical significance is indicated as P < 0.05 *, P < 0.01 **, and P < 0.001 ***. The exact sample sizes (n) and additional statistical details are provided in the corresponding figure legends.

### ADDITIONAL RESOURCES

N/A

