## Supporting Information for "Visualizing Functional State Landscapes of Intracellular Biomolecule Assemblies by Genetically Encoded Vibrational Proteins"


Hongjian He[1,2#], Yuwei Sun[1,2,3#], Zefan Li[4,5#], Guangrui Ding[1,2], Jing Zhang[4,5], George Abu Aqel[1,2], Dashan Dong[1,2], Mingsheng Li[1,2], Meng Zhang[1,2], Haonan Lin[1,2], Xinyan Teng[2,6], Shuo Yuan[7], Lulu Jiang[5,7]*, Hui-wang Ai[4,5]*, and Ji-Xin Cheng[1,2,6]*

[1]Department of Electrical and Computer Engineering, Boston University, Boston, MA 02215, USA

[2]Photonics Center, Boston University, Boston, MA 02215, USA

[3]Department of Molecular Biology, Cell Biology & Biochemistry, Boston University, Boston, MA 02215, USA

[4]Department of Molecular Physiology and Biological Physics, University of Virginia School of Medicine, Charlottesville, VA 22908, USA

[5]Center for Membrane and Cell Physiology, University of Virginia, Charlottesville, VA 22908, USA

[6]Department of Chemistry, Boston University, Boston, MA 02215, USA

[7]Department of Neuroscience and Center for Brain Immunology and Glia, University of Virginia School of Medicine, Charlottesville, VA 22908, USA


### Supporting notes:

#### Estimation of effective SRS detection volume and molecular occupancy

The effective SRS detection volume was estimated from the spatial overlap of the pump and Stokes beams. We modeled the beams as co-focused Gaussian beams and assumed diffraction-limited focusing, full use of the nominal objective numerical aperture, and a homogeneous refractive index of $n = 1.515$. For each beam $j$, the focal $1/e^2$ intensity radius and Rayleigh range were approximated as $w_j = \lambda_j / (\pi \, NA)$ and $z_j = \pi n w_j^2 / \lambda_j$, respectively.

The effective volume was defined as the integral of the product of the two intensity profiles normalized to their peak values. SRS pump–Stokes overlap model:

$$V_{eff} = \int \frac{I_p(r) I_s(r)}{I_p(0) I_s(0)} d^3 r = \frac{\pi^2}{2\sqrt{(w_p^{-2} + w_s^{-2})(w_p^{-2} z_s^{-2} + w_s^{-2} z_p^{-2})}}.$$

Using a nominal pump wavelength of 847 nm, a Stokes wavelength of 1,040 nm, and a 1.49 NA oil-immersion objective yielded $w_p \approx 181$ nm, $w_s \approx 222$ nm, and $V_{eff} \approx 0.020 \, \mathrm{\mu m}^3 = 2.0 \times 10^{-17}$ L. This value is a model-based estimate. The experimental volume depends on pupil filling, pump–Stokes alignment, and refractive-index mismatch at the sample interface.

For a uniform solution, the effective number of nitrile groups was calculated as $N_{eff} = C_{CN} N_A V_{eff}$, where $C_{CN}$ is the molar nitrile concentration and $N_A$ is the Avogadro constant. Each CNPhe or CNTrp molecule contains one nitrile group. The measured solution detection limits of 130-220 μM therefore correspond to approximately $1.6 \times 10^3 - 2.7 \times 10^3$ effective nitrile groups.

### Supporting figures:

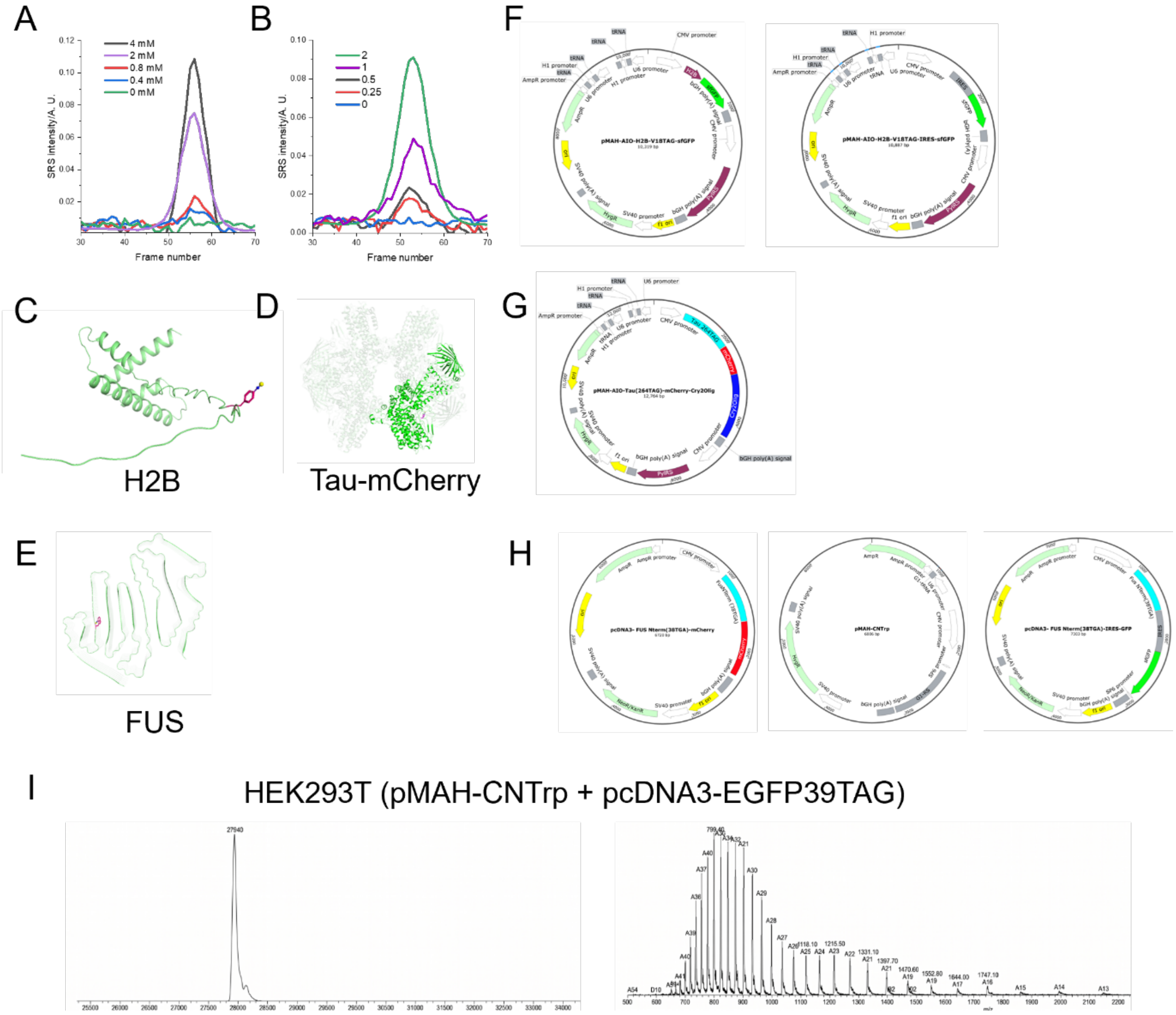


**Figure S1. Detection limits, predicted protein structures, plasmid designs, and mass spectrometric validation of genetically encoded vibrational proteins.**

(A, B) Concentration-dependent SRS signals of CNPhe (A) and CNTrp (B) at the indicated concentrations. SRS intensities are plotted against hyperspectral acquisition frame number. (C-E) AlphaFold 3-predicted structural models of representative GEVPs, including the H2B(18CNPhe) monomer (C), Tau(264CNPhe)-mCherry-Cry2Olig tetramer (D), and FUS(38CNTrp) hexamer (E). The predicted structures were visualized using PyMOL. The incorporated nitrile-containing residues are highlighted in magenta, with the nitrogen and carbon atoms of the C≡N group represented by yellow and blue spheres, respectively. (F) Plasmid maps for H2B(18CNPhe)-sfGFP and H2B(18CNPhe). (G) Plasmid map for Tau(264CNPhe)-mCherry-Cry2Olig. (H) Plasmid maps for the synthetase-tRNA pair recently reported for bacterial CNTrp incorporation, FUS(38CNTrp), and FUS(38CNTrp)-mCherry. (I)

Electrospray mass spectrometric validation of the incorporation of CNTrp into proteins, with GFP used as the model protein. Left, the deconvoluted spectra; right, the multicharged spectrum of GFP with CNTrp introduced at residue 39.

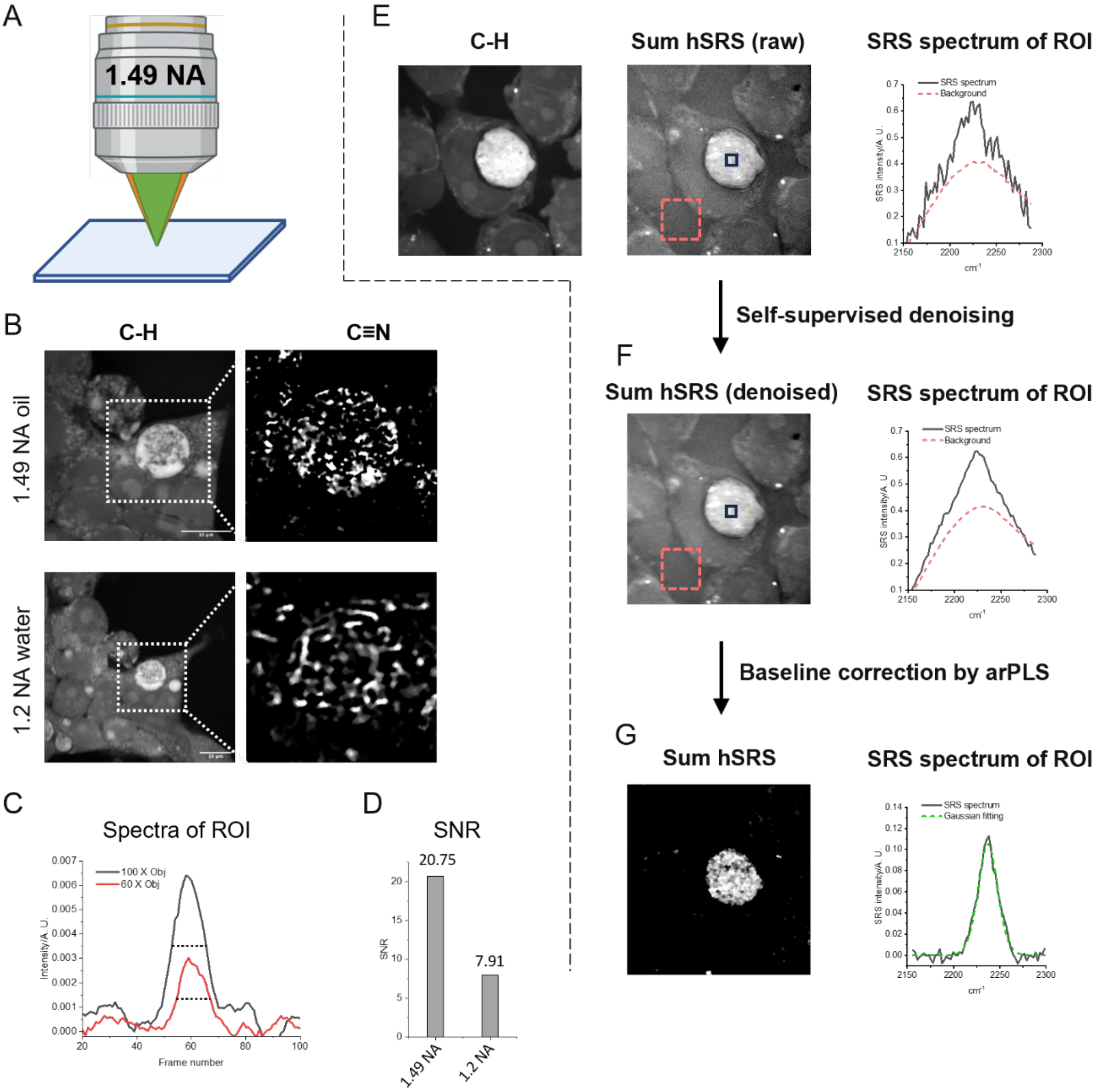


**Figure S2. Tight focusing and processing of hyperspectral SRS images.** (A) Tight focusing with an oil objective improves the SRS signal-to-noise ratio in the silent window. (B) C-H and C≡N images acquired with 1.49 NA oil- and 1.2 NA water-immersion objectives. Dotted boxes indicate enlarged regions. (C) Nuclear C≡N spectra. (D) SNR is the C≡N peak intensity divided by the standard deviation of the off-peak signal. (E–G) Summed hSRS images and ROI spectra from H2B(18CNPhe)-expressing HEK293T cells before processing (E), after self-supervised denoising (F), and after arPLS baseline correction (G).

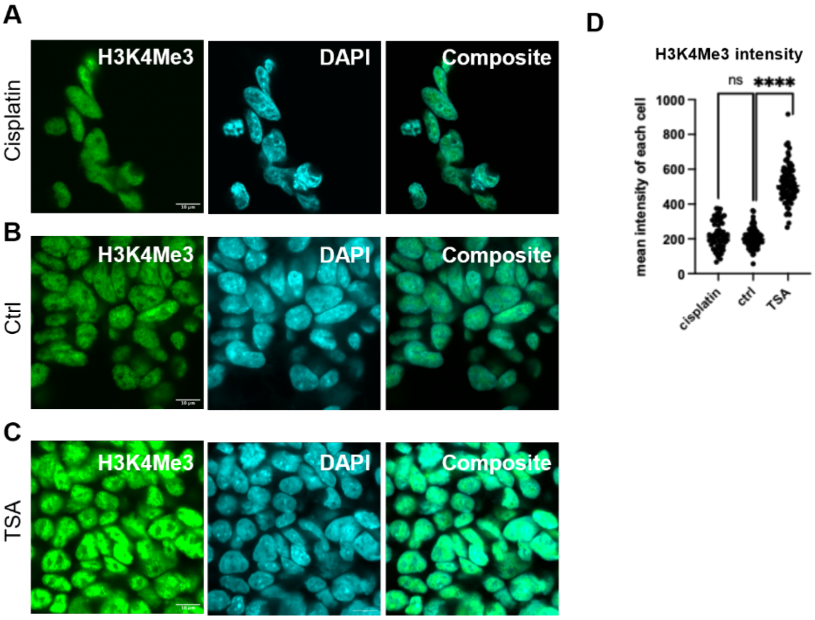


**Figure S3. Immunofluorescence validation of chromatin-state responses in SH-SY5Y cells. (A-C)** Representative immunofluorescence images of H3K4me3 (green) and DAPI (cyan) in SH-SY5Y cells under (A) cisplatin-treated, (B) untreated control, and (C) TSA-treated conditions. (D) The corresponding quantification of H3K4me3 fluorescence intensity. 60 cells were analyzed per condition. Each dot represents one cell. Statistical significance was determined using unpaired t-tests for the indicated comparisons. **** $P < 0.0001$; ns, not significant ($P > 0.05$). Scale bars, 10 μm, are indicated in the images.

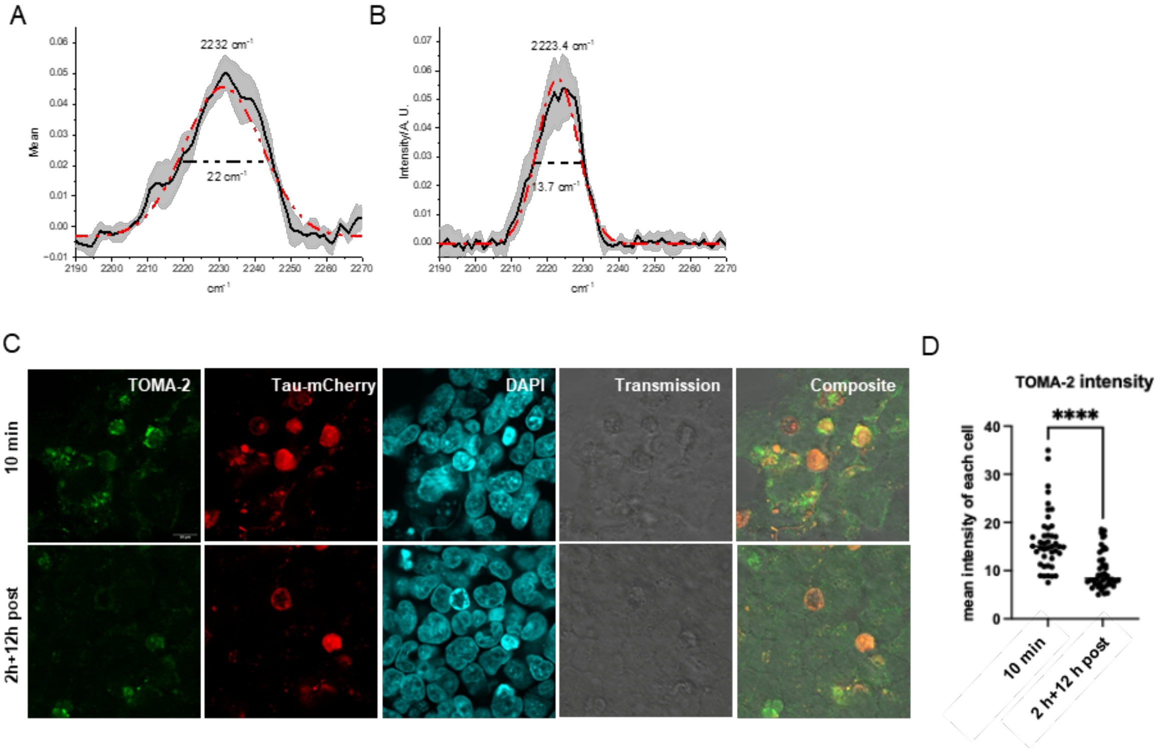


**Figure S4. Immunofluorescence validation of tau oligomer- and fibril-associated reference states.**

**(A, B)** Representative nitrile spectra collected from tau oligomers **(A)** and tau fibrils **(B)**. **(C)** TOMA-2 immunofluorescence (green), Tau-mCherry fluorescence (red), and DAPI staining (cyan) in HEK293T cells expressing Tau(264CNPhe)-mCherry-Cry2Olig after 10 min of blue-light illumination (top) or 2 h of illumination followed by 12 h of post-illumination incubation (bottom). **(D)** The corresponding quantification of TOMA-2 fluorescence intensity. Scale bars, 10 μm.

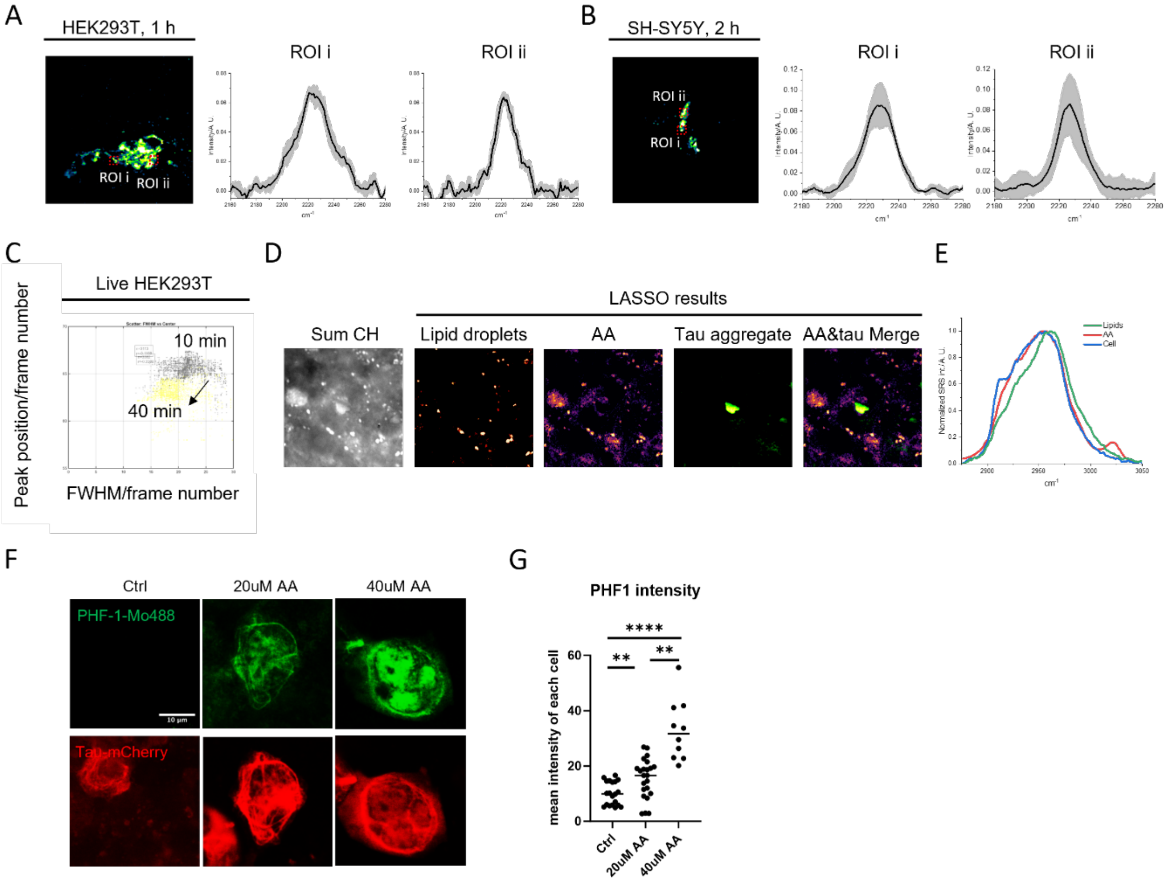


**Figure S5. GEVPs reveal continuous functional-state transitions of tau aggregates.** (A) Characteristic nitrile vibrational spectra obtained from the tau aggregates shown in Figure 5A. (B) Characteristic nitrile vibrational spectra obtained from the tau aggregates shown in Figure 5B. (C) Scatter plot of peak position vs. FWHM of tau aggregates in the same HEK293T cell after continuous exposure to blue light for 10 and 40 min. (D) Label-free imaging of AA in tau aggregate-containing HEK293T cells. (E) SRS spectra of AA, triacylglycerol (TAG) and cell background. (F) Representative immunofluorescence images of PHF-1 (green), and fluorescence images of Tau-mCherry (red) in HEK293T cells expressing Tau(264CNPhe)-mCherry-Cry2Olig following treatment with 0 (Ctrl), 20, or 40 μM AA. (G) Corresponding quantification of mean PHF-1 fluorescence intensity per cell. Each dot represents one cell. Statistical significance is indicated for the comparisons shown (**$P < 0.01$, ****$P < 0.0001$). Scale bars, 10 μm.

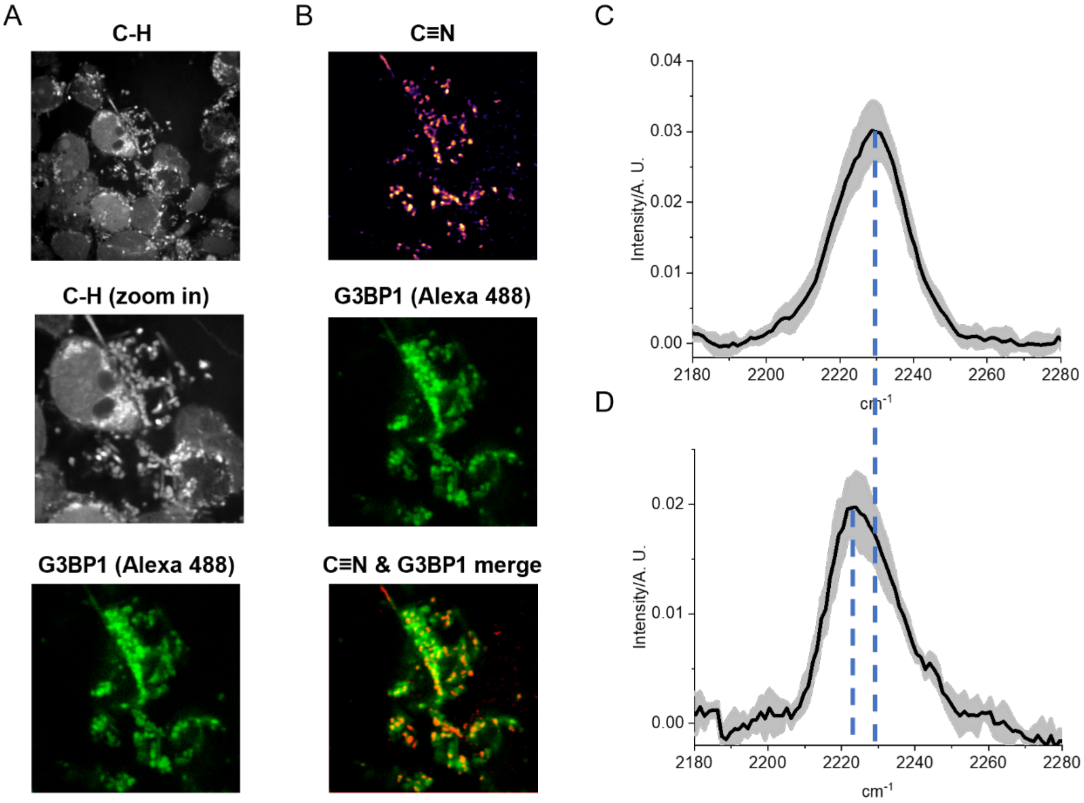


**Figure S6. Immunofluorescence validation of arsenite-induced changes in stress granule morphology.**

**(A)** SRS imaging of the C-H channel (gray) and two-photon immunofluorescence imaging of G3BP1 (green) in the same $NaAsO_2$-treated HEK293T cells shown in **Figure 6D**. (B) Colocalization of G3BP1 immunofluorescence and the nitrile signal in the same $NaAsO_2$-treated HEK293T cells shown in **Figure 6D**. **(C)** Representative C≡N spectra obtained from the intracellular FUS condensates in the $NaAsO_2$-treated group. **(D)** Representative C≡N spectra obtained from the intracellular FUS condensates in the drug-free group. More than five cells were analyzed per condition.

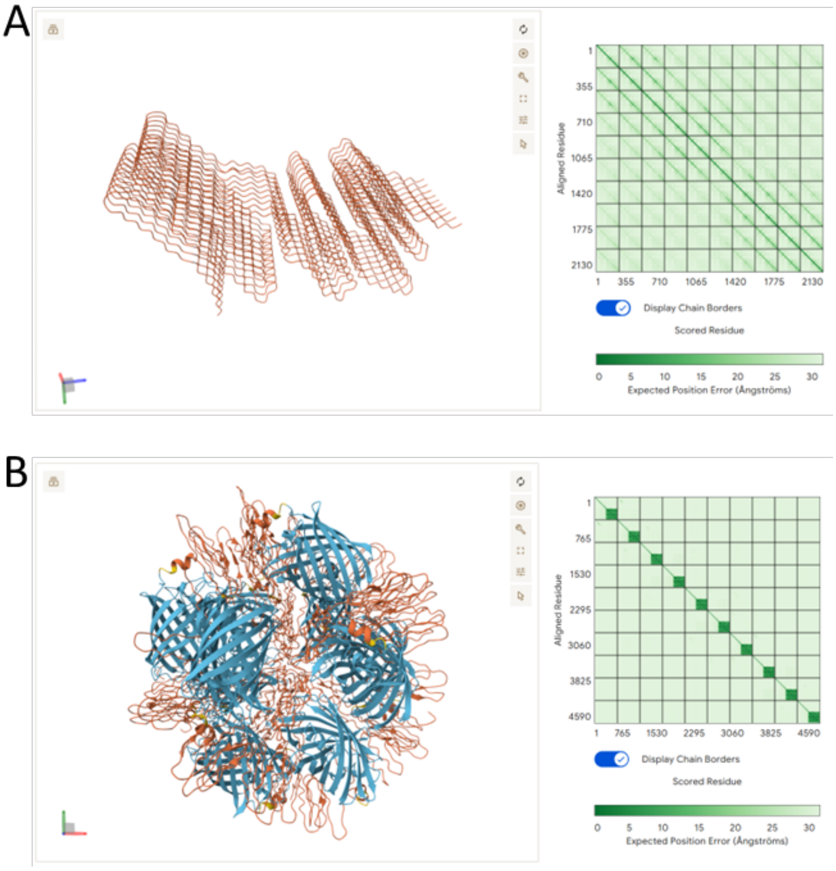


**Figure S7. AlphaFold 3 simulation of the condensate forms of FUS and FUS-mCherry proteins.** Shown are the predicted structural arrangements of FUS (A) and FUS-mCherry (B), with corresponding predicted aligned error (PAE) maps (right).
